# DAC4-regulated chromatin loops drive efficient transcription in *Leishmania*

**DOI:** 10.64898/2026.12.16.774247

**Authors:** Manoj Koirala, Lissa Cruz-Saavedra, Hanna Campbell-Irwin, Suellen Rodrigues Maran, Ariely Barbosa Leite, Tiago Rodrigues Ferreira, Nilmar Silvio Moretti, Igor Cestari

**Affiliations:** Institute of Parasitology, McGill University; Sainte-Anne-de-Bellevue, Quebec, H9X 3V9, Canada; Department of Microbiology, Immunology and Parasitology, Federal University of São Paulo; São Paulo, 04024-002, Brazil; Department of Cellular and Molecular Biology, Ribeirão Preto Medical School, University of São Paulo, Ribeirão Preto, São Paulo, 14049-900, Brazil

## Abstract

Chromatin loops regulate interactions between gene regulatory elements in eukaryotes. Unlike most eukaryotes, kinetoplastid parasites lack canonical RNA polymerase II promoters and instead rely on polycistronic transcription driven by poorly understood initiation mechanisms. Here we show that *Leishmania mexicana* chromosomes occupy distinct territories and are interconnected by defined loci that assemble into an interchromosomal contact hub. Chromosomes fold into loops that span polycistronic transcription units and bring their start sites into proximity. Loop anchors converge at the hub, clustering transcription start sites across the genome and centralizing transcription initiation. Deletion of the histone deacetylase DAC4 disrupts loops and the interchromosomal hub, accompanied by hyperacetylation of H2A and H2B.V and decreased gene expression across polycistronic transcription units. Together, these findings reveal a DAC4-regulated chromatin architecture that tethers transcription start sites across chromosomes, supporting a model in which spatial proximity coordinates polymerase loading and recycling for efficient gene expression.

## Introduction

Chromatin loops are long-range three-dimensional (3D) folding of DNA that coordinates interactions between distal genomic regions, such as promoters and enhancers, to control gene expression ^1–4^. They are also involved in restricting silent genes from transcriptionally active regions ^5^ and in joining distal genomic regions to facilitate DNA repair and recombination ^6^. In vertebrates, they are primarily formed by loop extrusion mediated by the cohesin complex and the CCCTC-binding factor (CTCF) ^3^. In this model, the ring-shaped cohesin complex extrudes DNA in an ATP-dependent process that is arrested when cohesin interacts with CTCF at convergent sites, thereby defining loop-contact anchors. Alternative loop capture and transcription-driven models have been proposed ^7^, in which RNA polymerase transcription pushes or relocalizes cohesin or condensin complexes along DNA ^8,9^. Loops are also associated with the assembly of topologically associating domains (TADs), which can be formed by similar mechanisms, leading to domains of rich self-interacting chromatin ^3,10^.

Loops have been identified in various eukaryotes, including mammals ^6^, yeast ^8^, Drosophila ^4^, and trypanosomes ^11,12^, as well as in prokaryotes ^13^. Interestingly, loops in prokaryotes are formed by loop extrusion via condensin and nucleoid-associated proteins ^13,14^, indicating distinct machinery evolved for chromatin organization. Condensin also contributes to loop formation in *Caenorhabditis elegans* and mammalian cells ^15,16^, suggesting the mechanism was retained or evolved independently in eukaryotes. Notably, CTFC has not been identified in nematodes or kinetoplastid parasites (e.g., *Trypanosoma brucei*), implying divergent mechanisms for loop formation in these organisms. The sister chromatid cohesion 1 (SCC1) has been found in *T. brucei* ^17^ associated with telomeric expression sites ^17,18^; however, its requirement for loop formation is unknown. Trypanosomes and *Leishmania* are single-celled protozoan parasites of humans and animals, and they diverged early in eukaryote evolution ^19^. Identifying distinct machinery involved in chromatin folding may broaden our understanding of genome organization but also provide new strategies for disease control.

*Leishmania sp.* cause leishmaniasis, which affects ∼1 million people annually and is endemic in 99 countries ^20^. These organisms lack canonical RNA polymerase II (RNAPII) promoters and instead rely on continuous transcription of dozens of genes organized into polycistronic transcription units (PTUs). Transcription of PTUs produces long mRNAs that are processed by trans-splicing and polyadenylation ^21^. This polycistronic gene organization is found in other kinetoplastid parasites ^21^ and in worms such as *C. elegans* ^22^. In kinetoplastids, histone marks such as H2A.Z, H2B.V, H3ac, and bromodomain factors (BDF) are associated with PTU transcription start sites ^23–27^, whereas base J and H3.V are enriched at transcription termination sites ^28–30^. It remains unclear how RNAPII are recruited to transcription start sites (TSSs). The presence of TADs and loops was shown in *T. brucei* to coordinate contacts among PTUs ^11,12^ suggesting that 3D genome organization might help coordinate transcription.

Here we combine Hi-C, transcriptional profiling, and polymer simulations to reveal how the 3D genome architecture of *Leishmania mexicana* assembles TSSs into spatial proximity to optimize transcription in the absence of canonical promoters. We show that chromosomes occupy distinct territories and are interconnected via defined interchromosomal contact loci, forming a single chromatin interaction hub. Chromosomes fold into multiple loops that span PTUs and bring TSSs together. Loop anchors interact with the hub, connecting TSSs across the genome to centralize transcription initiation. Notably, deletion of the class IIa histone deacetylase orthologue 4 (DAC4) disrupts both chromatin loops and the interchromosomal hub, triggering a genome-wide reduction in transcription. These findings reveal how 3D genome architecture evolved to sustain transcription, supporting a model in which clustered TSSs facilitate RNA polymerase loading and recycling for efficient gene expression.

## Results

### Chromosomes are organized into spatial territories and interact through specific loci

To determine the chromatin spatial organization in *L. mexicana*, we first reassembled its genome using Oxford Nanopore sequencing, Illumina reads, and Hi-C data (**Fig. S1**). The genome was assembled with N50 of 1.12 Mb and L50 of 10, resulting in 34 complete chromosomes, 25 with telomeres, and assigned centromeres (**Table S1 and S2**). It reduced the number of extra contigs from 588 ^31^ to 15, improving chromosome assembly and genome contiguity, and includes the mitochondrial maxicircle genome (**Table S1**). The genome is diploid except for chromosomes 3 and 16, which are trisomic, and chromosome 30, which is tetrasomic (**Fig. S1**). Consistent with previous assemblies ^31,32^, chromosomes varied in size (**Fig. S2**): 12 were shorter than 0.61 Mb (hereafter termed small chromosomes: 1-7, 9-12), 13 were between 0.61 and 1 Mb (intermediate chromosomes: 13-19, 21-26), and 8 were longer than 1.1 Mb and up to 3.4 Mb (large chromosomes: 8, 20, 27-34). Hi-C data of wild-type (WT) *L. mexicana* promastigotes (209.1 M cis and 41.7 M trans interactions; **Table S3**) showed a significant number of contacts shared among small and intermediate chromosomes, whereas large chromosomes primarily shared contacts between themselves (**Fig. 1A-B**), suggesting a correlation between chromosome size and their spatial organization within the nucleus. To test whether chromosome size affected spatial arrangement, we compared expected interchromosomal contacts, corrected for chromosome-size bias, with observed contacts. The data showed a strong correlation (Pearson’s r = 0.82) between interchromosomal contact and chromosome size (**Fig. 1C**), with small and intermediate chromosomes clustering more closely than the large chromosomes.

**Fig. 1.**
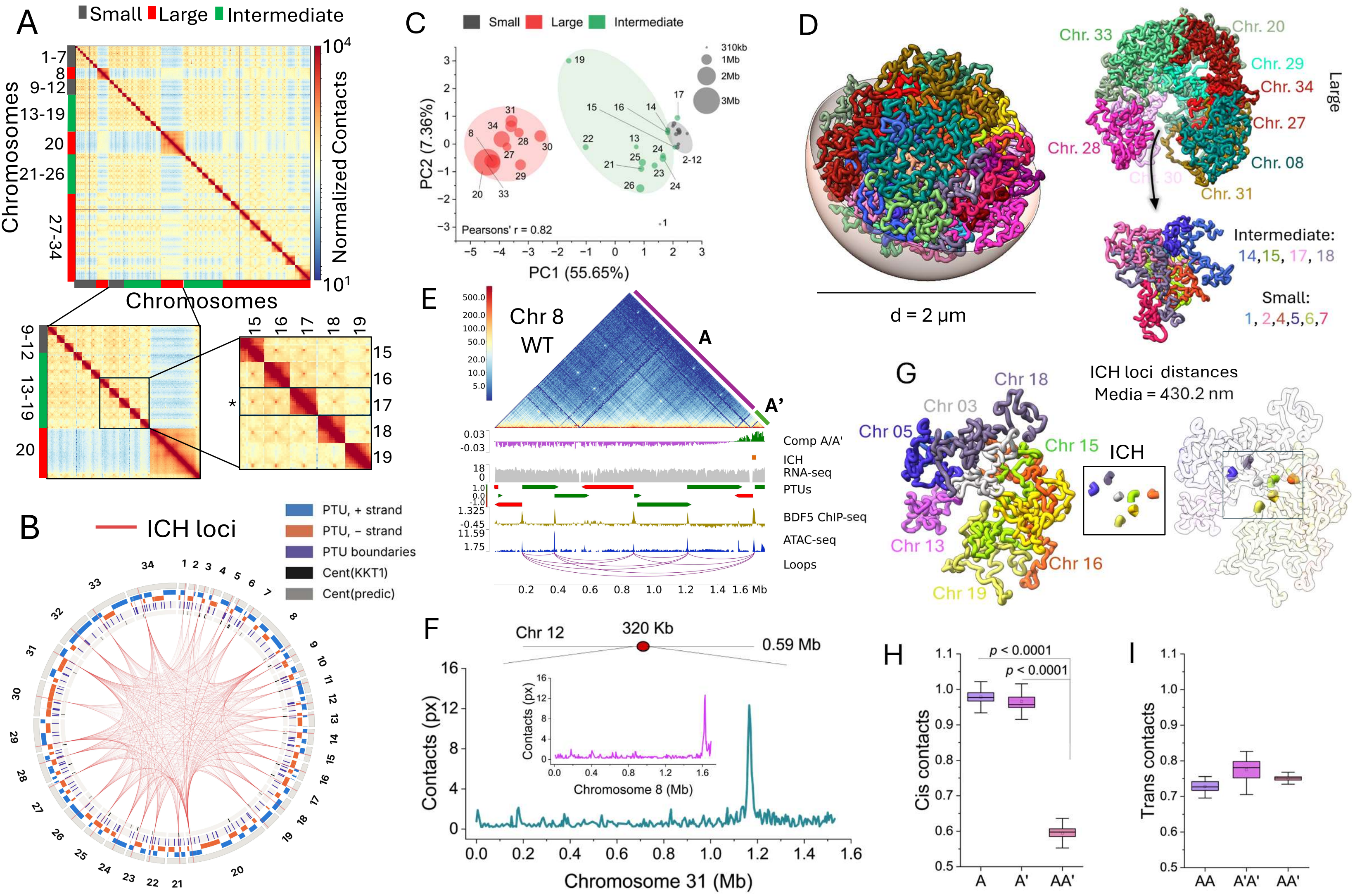
Shared territories and defined interchromosomal contacts spatially organize *Leishmania* chromosomes. **A)** Hi-C heatmap of *L. mexicana* promastigotes chromosome contacts at 50 kb resolution. The 34 chromosomes were organized into small, intermediate, and large sizes. The insets below (left) highlight extensive contacts between small and intermediate chromosomes, and (right) site-specific enriched contacting loci (ICH loci). **B)** A circular plot shows trans contact enrichment among chromosomes through ICH loci. **C)** PCA of chromosome trans contacts correlated to chromosome size. **D)** Hi-C-based 3D model of the genome (left) with large outer (top right) and inner small/intermediate-sized (bottom right) chromosomes. d = diameter. Model based on haploid genome assembly. **E)** Hi-C heatmap of chromosome 8 at 5 kb resolution showing A and A’ compartments (Comp A/A’), location of ICH loci, RNA-seq of WT *L. mexicana* promastigotes, PTUs (arrows; green and red are + and – strands, respectively), BDF5 ChIP-seq, ATAC-seq, and loops. **F)** Quantification of ICH loci (Chr 12 viewpoint) contacting chromosomes 31 and 8 (inset). **G)** Hi-C-based 3D genome model of chromosomes showing physical proximity of ICH loci. **H)** Quantification of cis-contacts within A, A’, and between A and A’ (AA’) compartments. **I)** Quantification of contacts between compartments of different chromosomes. Hi-C data from three biological replicates were summed and balanced. Data in H and I are from observed/expected normalized data.

Using Hi-C data, we generated a three-dimensional (3D) model of the genome (**Fig. 1D**). The model showed an inverse correlation between 3D distances and experimental interaction frequencies (**Fig. S3,** Spearman’s ρ = -0.219, *p* = 1.1×10^−66^), i.e., higher interaction frequencies are associated with shorter 3D contact distances. In the model, large chromosomes occupied their own territories and formed a shell around small and intermediate chromosomes (**Fig. 1D**, **Fig. S4**, and **Movie S1**). In contrast, small and intermediate chromosomes appeared intertwined, sharing an inner nuclear territory, consistent with their enriched trans-contacts (**Fig. 1A-C**). Notably, interchromosomal interactions were not random but enriched at specific loci (**Fig. 1A** *inset* and **1B**). Each chromosome contained a specific locus for multi-chromosome interactions, forming an interchromosomal contact hub (ICH) (**Fig. 1B, E-F, Fig. S5**). The chromosomal loci forming ICH correlated with PTU boundaries (Spearman ρ = 0.96, p-value = 7.94×10^−24^), with the mean distance from an ICH locus to the nearest PTU at 126 bp (± 0-2940 bp) (**Fig. 1B, Fig. S5)**. Only two of the ICH loci overlapped with KKT1-ChIP-seq signal (**Fig. 1B**), indicating that some but not all loci overlapped with centromeres. Using the 3D model, we calculated the physical distance between ICH loci, revealing a median of 430.2 nm (interquartile range [IQR], 329.6–569.2 nm; nuclear diameter, 2 µm) (**Fig. 1G**), indicating that ICHs are formed by closely positioned chromatin loci resulting in a defined spatial chromatin architecture.

Some *L. mexicana* chromosomes formed two distinct compartments (**Fig. 1E**). RNA-seq analysis of promastigotes revealed that compartments are equally transcribed, indicating the absence of B compartments (i.e., silent heterochromatin) (**Fig. 1E** and **Fig. S6**). Hence, we defined the compartments as A and A’, both transcribed. Notably, there were significant short- and long-range interactions within each compartment, but low contacts between A and A’, indicating a clear chromosomal segmentation (**Fig. 1H**). This suggests that A and A’ compartments arise from interactions among different chromosomes, splitting chromosomes into two distinct domains, as shown in the 3D model (**Fig. 1G**). This is consistent with the observation of similar AA, A’A’, and AA’ interactions across chromosomes (**Fig. 1I**), indicating random interactions among different chromosome compartments arising from their intermingled organization. The data suggest that small to intermediate chromosomes occupy nuclear territories distinct from large chromosomes, with interchromosomal interactions occurring at defined loci.

### Loops connect transcription start sites at interchromosomal contact hubs

The Hi-C data revealed 357 loops in *L. mexicana* (**Fig. 2A-B and Fig. 1E; Data S1**). The loops had a mean length of 674.8 kb (IQR, 260-940 kb; median, 490 kb), with the smallest loops averaging 233.33 kb (IQR, 148.75-296.25 kb; median, 215 kb). There was a high correlation (Pearson’s r = 0.97) between loop anchors and the boundaries of PTUs (**Fig. 2C**), with loop anchors often closer to TSSs at 261.8 bp ± 5766 bp (Pearson’s r = 0.97, *p* < 0.0001) than to TTSs (1669 ± 8227, Pearson’s r = 0.96, *p* < 0.0001; **Fig. 2C-D**), and most (∼70%) PTUs were found within loops (**Fig. S7, Fig. 2A-B**). The data indicate that PTUs are typically enclosed within loops anchored at their TSSs. Interestingly, all tRNAs and most rRNA genes were also within loops (**Fig. S7**). We analyzed the smallest loops encompassing a genomic feature (mRNAs, tRNAs, or rRNAs) and found that loops encompassing tRNAs and rRNAs are typically ∼100 kb shorter than the smallest loops encompassing mRNAs (**Fig. 2E**), with a few polymerase-specific loops identified (**Fig. S7**), although most tRNA and rRNA loci are small, collapsing into loops including mRNA-containing PTUs; perhaps due to matrix resolution or limitations in loop-searching algorithms.

**Fig. 2.**
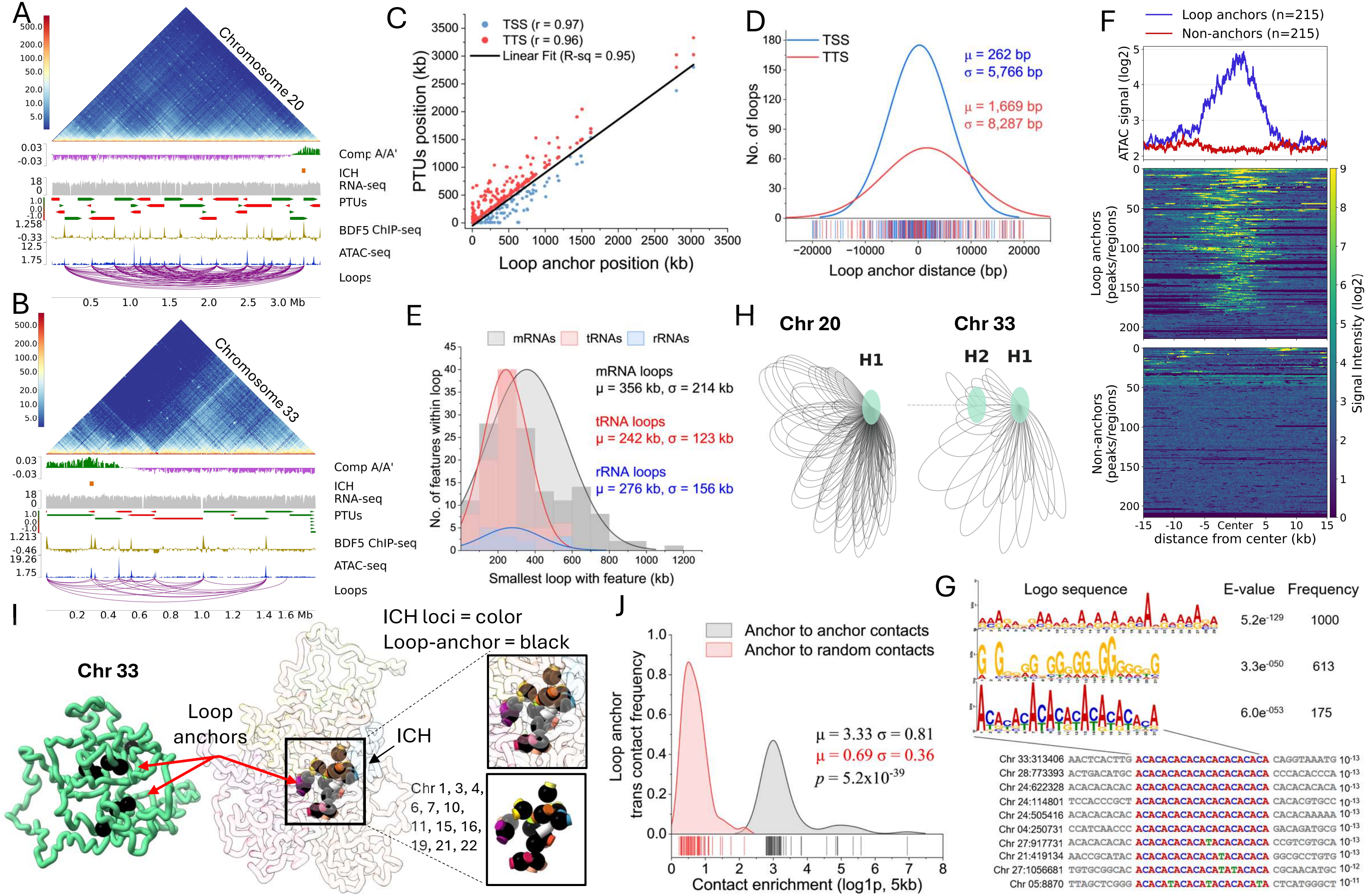
Loops coordinate contacts between PTUs’ transcription start sites. **A-B)** Hi-C heatmap at 5 kb resolution of chromosome 20 (A) and 33 (B). The plot shows compartment (Comp A/A’), ICH loci, PTUs (arrows; green and red are + and – strands), BDF5 ChIP-seq, ATAC-seq, and loops. **C)** Correlation analysis between loop anchor sites and PTU TSS and TTS sites. **D)** Distribution of loop anchor distances from TSS or TTS. The mean (µ) and standard deviation of the mean (α) are shown. **E)** Distribution of smallest loops and number of features (mRNA-containing PTUs, tRNA, and rRNAs) per loop. The mean (µ) and standard deviation of the mean (α) are shown. **F)** Quantification of ATAC-seq peak enrichment correlation with loop anchors. Non-anchors are randomly selected genomic regions of the same length as loop anchors. **G)** Motif analysis of ATAC-seq peak sequences. The logo shows enriched sequences; frequency, how many times motifs were found in ATAC-seq peak sequences; and E-value, the likelihood that the sequence match occurred by chance. **H)** Computer-based loop-and-hub diagram built from loop anchor coordinates of chromosomes 20 (left) and 33 (right). **I**) Hi-C-based 3D model of chromosome 33. Black spheres show loop anchors. Middle, 3D model of genome showing a subset of 12 chromosomes. The boxes show loop-anchors proximity between themselves and to the ICH loci. **J)** Quantification of trans contacts among loop anchors from different chromosomes. Anchor random contacts are genomic regions other than loop anchors, randomly selected. The mean (µ), standard deviation of the mean (α), and *p-*value are shown. Hi-C data from three biological replicates were summed, balanced and normalized.

We performed assay for transposase-accessible chromatin using DNA sequencing (ATAC-seq) of promastigotes and found that open chromatin peaks at the beginning of the PTUs (**Fig. 2A-B**). The ATAC-seq open chromatin sites also correlated with loop anchor sites (**Fig. 2F**; point-biserial correlation, r*_pb_* = 0.721, *p* < 0.0001). Open chromatin is associated with sites of polymerase loading for transcription initiation ^33–35^. The ATAC-seq peaks also overlapped with bromodomain 5 (BDF5) binding sites (**Fig. 2A-B**), which were shown to be essential for transcription in *L. mexicana* ^25^, supporting that loop anchors spatially connect TSSs. Analysis of the ATAC-seq peak motifs showed a high frequency of A/G and ACA repeats (**Fig. 2G**), suggesting they might be part of the loop-anchor recognition sequence. The data show that loop anchors spatially connect multiple TSSs, thereby forming a centralized polymerase-loading site.

We reasoned that multiple loop anchors might interact to form spatial hubs for polymerase loading and transcription initiation. We developed a computational network visualization that takes loop anchor coordinates, identifies shared anchor interaction nodes (hubs), and visualizes them in a loop-and-hub diagram. The data show that all loops in chromosome 20 (89 loops) converged on a single node, whereas chromosome 33 (25 loops) converged on two nodes, suggesting that a few spatial nodes connect PTU’s TSSs and TTSs (the latter due to their proximity to TSSs) (**Fig. 2H**). A similar arrangement was observed across all chromosomes, with typically one to three nodes per chromosome (**Data S2**). A 3D model of chromosome 33 also showed loop-anchor proximal interactions with two hubs (**Fig. 2I**, *left*). Quantification of closed-loop anchor median distances from 200 convergent 3D models revealed 85.1 nm (IRQ, 65-98.2 nm) (**Fig. S5**). The data suggest that *L. mexicana* chromosomes form numerous loops that encompass polymerase-specific features and that loops anchor different PTUs through their TSSs into a common loop-anchor contact hub.

This loop-and-hub organization could reduce the number of independent RNAP II loading sites by clustering multiple TSSs at a shared spatial location. Given that many tRNAs and rRNAs were also within loops (**Fig. 2E and Fig. S7**), some of which differed from mRNA loops, tRNA loops could spatially segregate tRNAs, organizing them for RNAP III transcription even though they share the same loop-anchor contact hub (**Fig. 2H**). If accurate, this model predicts that loop interactions should also occur between different chromosomes, as these could facilitate transcription initiation, polymerase recycling, and localized RNA processing. Analysis of loop-anchor contacts between different chromosomes showed significant enrichment (fold-change = 26.94, *p*-value = 5.2×10^−39^) for loop-anchor trans contacts (**Fig. 2J**), with a calculated median loop-anchor distance of 335 nm (IQR, 217.6-482.3 nm) (**Fig. S5**). Because both loop anchors and ICH loci localize at PTU boundaries, we investigated their spatial relationship. We found that they are also closely positioned in space, as indicated in the 3D model (**Fig. 2I***, right*), with a calculated median loop-anchor-to-ICH-loci distance of 253.6 nm (IQR, 57-531.5). This supports a model in which chromosomes co-interact via their loop-anchor sites (near TSSs) and ICH loci, resulting in clustered TSSs at the ICH. This organization might facilitate RNA polymerase loading and likely the creation of localized RNA-production factories.

### DAC4 regulates the formation of loops and interchromosomal contact hub

Histone deacetylases are enriched at the onset of PTUs and at chromosome compartment boundaries in kinetoplastid parasites ^11,23,26^. Hence, we decided to knock out the nuclear-localized DAC4 in *L. mexicana* promastigotes using the Cas9/T7 expressing cell line ^36^ to determine if it affects loop formation. The DAC4 alleles were replaced with drug-resistance genes by CRISPR/Cas9-mediated homologous recombination followed by selection of drug-resistant cells, and the gene knockout was confirmed by genome sequencing ^37^. The DAC4 knockout (DAC4 KO) did not significantly affect *L. mexicana* promastigote growth ^37^, with a doubling time of 6.5 hours, similar to the parental cells’ 6.25 hours. Notably, Hi-C analysis showed nearly complete disruption of loop formation in DAC4 KO cells (**Fig. 3A-B**, **Data S1**). Reintroducing an ectopic copy of the DAC4 gene (DAC4 ab, *add back*) restored the loops (**Fig. 3A-B**), confirming that DAC4 is required to establish or maintain chromatin loops. The apparent increase in loop signal in the DAC4 ab might reflect DAC4 expression levels ^37^, suggesting a population-level dosage effect. There was also a significant decrease in loops per hub in the DAC4 KO (**Fig. 3C**), which was also restored in the DAC4 ab cell line. This feature was recapitulated in the 3D model, which showed increased spatial distancing of loop-anchor sites in DAC4 KO (610 nm ± 302 nm) compared to WT cells (378 nm ± 204 nm, **Fig. 3D, Fig. S8**).

**Fig. 3.**
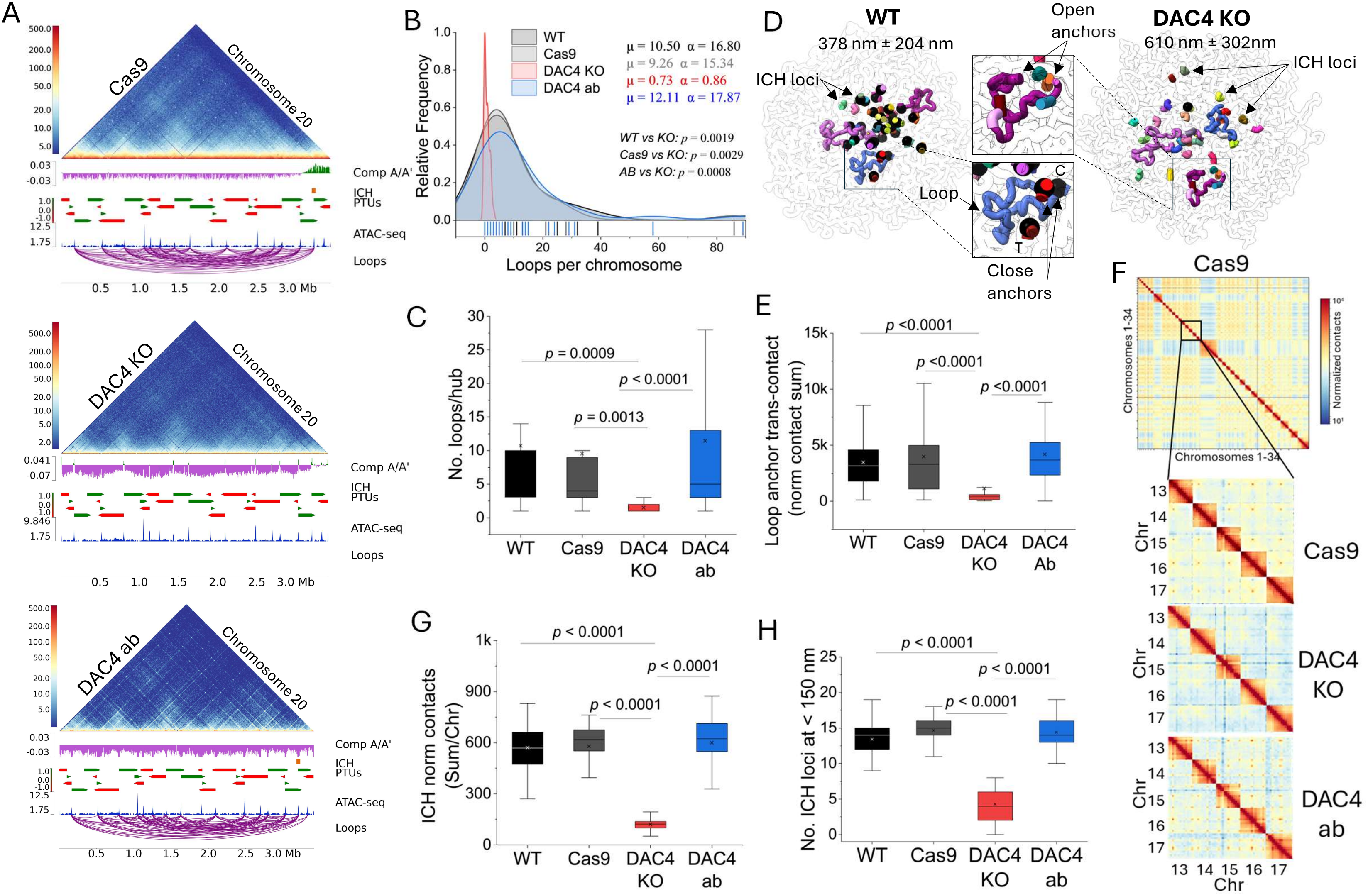
DAC4 regulates loop formation and ICH assembly. **A)** Hi-C heatmap of Cas9, DAC4 KO, and DAC4 ab at 5 kb resolution. The plot shows compartments (Comp A/A’), ICH loci, PTUs (arrows; green and red are + and – strands), ATAC-seq, and loops. **B)** Distribution of the number of loops per chromosome. The mean (α) loops per chromosome and *p-*values are shown. **C)** Quantification of the number of chromosome loops forming spatial hubs. **D)** Hi-C-based 3D model of *L. mexicana* genome showing ICH loci (colour) and loop anchors (black sphere) for WT and DAC4 KO cells. The magnified view of the boxes (middle) shows a closed loop in WT cells and an open loop in DAC4 KO cells. 3D model with 3,000,000 iterations. Calculated distances are included. **E)** Quantification of loop-anchor contact among different chromosomes. **F)** Hi-C heatmap of Cas9 (left) and magnified view of chromosomes 13 to 17 in Cas9, DAC4KO, and DAC4 ab. Note the dots showing site-specific trans-contacts (ICH loci) in Cas9 and DAC4 ab, but absent from DAC4 KO. **G)** Quantification of ICH loci contacts across all chromosomes. **H)** Quantification of ICH loci at distances below 150 nm based on the 3D model. Figures C, E, G, and H show box plots with the median (horizontal bar), mean (circle), IQR (box), and outliers (whiskers). *P-*values < 0.0001 are shown as *p* < 0.001; otherwise, values are shown. Data shown are from three biological replicates. Hi-C data for each cell type were summed, balanced and normalized for comparisons. All contacts collected at 5 kb resolution.

Furthermore, interactions between loop anchors from different chromosomes were also disrupted in a DAC4-dependent manner (**Fig. 3E**), indicating that DAC4 is required for loop formation and their anchor trans-interactions.

Because loop anchors interact at ICHs, we wondered whether ICHs were also DAC4-dependent. Notably, DAC4 KO cells showed disrupted ICHs (**Fig. 3F-G**), which were restored in DAC4 ab cells. The 3D model also showed increased distancing of ICH loci (677.3 nm, IQR 499.4-845.1 nm) and loop anchors to ICH loci (304.75 nm, IQR 104.5–1486.2) (**Fig. 3D-H, Fig. S8**) in DAC4 KO cells compared to WT cells, consistent with their disruption (**Fig. 3G**). Nevertheless, contacts across chromosomes still occurred, albeit randomly distributed (**Fig. S9**). The data indicate that DAC4 is required for formation of both loops and ICHs. Interestingly, DAC4 deletion did not disrupt TADs (**Fig. S10, Data S3**), suggesting that TADs and loops form through independent mechanisms in *L. mexicana*. This is not unusual, as ∼50% of TADs in mammals form independently of loops (corner dots) and are CTCF-independent ^3,6,10^. The data show DAC4-dependent loops and ICH assembly, suggesting acetylation regulates loop formation in this eukaryote.

### Loops form extending through PTUs and converge with interchromosomal contact hub

The Hi-C data in our WT and Cas9 cells reveal extensive stripes and fountains, key hallmarks of extrusion-mediated loops ^8–10,13,38^. Stripes appear when a single genomic site frequently contacts a long stretch of DNA, whereas fountains appear as symmetrical, multi-directional cross-type stripe patterns that mark chromatin-folding origin sites (**Fig. 4A-B**; *arrows*). The symmetrical stripes originated at convergent or divergent PTU boundaries and extended across entire PTUs (**Fig. 4B-C**). This indicates that loop formation initiates at a PTU boundary, tracks across its entire length, and anchors at the opposite boundary (**Fig. 4B-C**). This process then continues at the subsequent PTU and across the entire chromosome (**Fig. 4B**; see also **Figs. 2A** and **3A**), suggesting that transcription might provide a physical force for loop formation in *Leishmania*, as proposed for some organisms ^8,38^, or delimit loop anchoring sites. As transcription terminates, the loop anchor stalls at PTU boundaries, generating the characteristic chromatin contact-enriched fountain patterns (**Fig. 4C**; *see Cas9 and DAC4 ab*). Notably, DAC4 deletion disrupted the stripes (**Fig. 4C-D**), indicating that DAC4 is required for loop formation, not solely for loop stabilization. Given that BDF5 was shown to interact with the cohesin loader sister chromatid cohesion 2 (SCC2) ^25^ the loops are likely formed by extrusion from TSSs and stall at PTU ends, which are enriched with chromatin-binding proteins ^11,24–26^. DAC4 may regulate protein-chromatin interactions for loop formation.

**Fig. 4.**
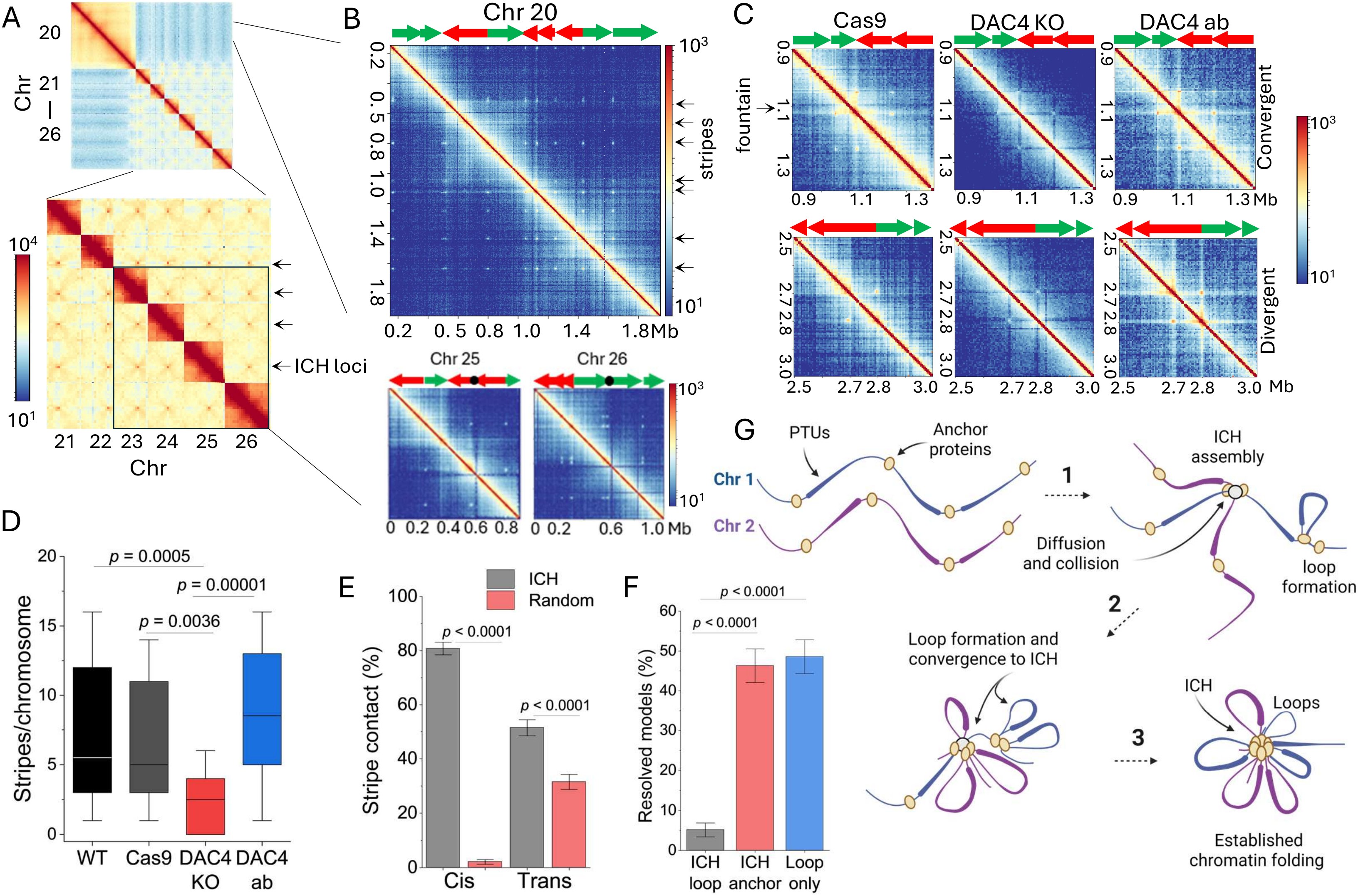
Loops form extending through PTUs and coalesce with the ICH. (**A**) Segment of Hi-C heatmap from WT *L. mexicana* at 50 Kb resolution (chromosomes 20-26). Arrows indicate ICH loci. **B**) Top, Hi-C heatmap of chromosome 20 segment (0.2-2.0 Mb) showing loops (dots) and stripes (indicated by arrows). Below, Hi-C heatmaps of chromosomes 25 and 26; the black sphere represents the ICH locus. PTU orientations are indicated on top (green, + strands; red, - strands). **C**) Hi-C heatmap shows fountains (black arrow) in convergent and divergent PTU boundaries. PTU orientations are indicated on top (green, + strands; red, - strands). **D**) Quantification of stripes/chromosomes in WT, Cas9, DAC4 KO, and DAC4 ab cells. The figure shows box plots with the median (horizontal bar), mean (circle), IQR (box), and outliers (whiskers). **E**) Quantification of stripe contact associated with ICH of the same (cis) or different (trans) chromosomes. The bars show the mean ± standard deviation of the mean (SEM). **F**) Quantification from 3D models of ICH contacting two loop anchors (i.e., closed loops); one loop anchor contacting ICH (ICH anchor), and loops folded independently of ICH. 1,000 models were used for the analysis. **G**) Schematic model of loop and ICH formation. During or after DNA synthesis, chromosomes interact via diffusion and collision, likely stabilized by protein-protein interactions. Loops can form independently of ICH, but will eventually converge with them, resulting in numerous loops anchored to the ICH. *P-*values < 0.00001 are shown as *p* < 0.0001; otherwise, values are shown. Data shown are from three biological replicates. Hi-C data for each cell type were summed, balanced and normalized for comparisons. All contacts collected at 5 kb resolution.

Because we observed loop formation at ICH loci (**Fig. 4B**), we sought to determine whether loop formation is mechanistically coupled to ICH docking or whether loops can assemble independently. We quantified the physical cis and trans interaction frequencies between loop-forming chromatin (stripes) and ICH loci across chromosomes. We found that 80.8% of loop-forming chromatin on one chromosome spatially contacts the same-chromosome ICH locus (**Fig. 4E**). Furthermore, 51.4% of the loop-forming chromatin established physical contacts with ICH loci on completely different chromosomes (**Fig. 4E**), consistent with their physical proximity (**Fig. 3D-H**). The contact frequencies suggest that loop formation is integrated with ICH location, suggesting that ICHs may structurally support loop formation. To gain additional insights into the stepwise assembly of loops and ICHs, we used polymer simulation through our Hi-C-based 3D model, an ensemble of 3 million Monte Carlo iterations. The model allows us to trace loop and ICH formation trajectories by calculating ICH loci and loop-anchor distances every 3,000 iterations, yielding 1,000 models as discrete structural snapshots. First, we tracked ICH and loop-anchor loci (n = 353) that formed structures during the trajectory and found that 89.5% docked to form ICH before those forming loops (10.5%, *p* = 1.78 × 10⁻⁴, **Fig. S11**), indicating ICH assembly might precede loop formation. Furthermore, 5.1% of the converged models contained fully folded loops connected to the ICH (**Fig. 4F**, *p-*value = 3.18×10^−10^).

However, most interacting models split into two distinct groups: 46.3% contained a docking intermediate in which at least one loop anchor was tethered to an ICH while the loop remained open, and 48.6% exhibited loop formation independent of ICHs. The Hi-C data and 3D model suggest that most loop anchors dock on ICH during formation or coalesce with them after formation (**Fig. 3D-H**), indicating that the ICH may create a nucleation site for chromatin 3D organization.

Because ICH loci are the main contact sites for interchromosomal interactions, a plausible model for chromatin organization in *Leishmania* involves initial ICH assembly via random chromatin diffusion and collision during or after DNA synthesis (**Fig. 4G**). As these contacts form, potentially stabilized through interchromosomal anchoring factors regulated by DAC4, loops form with anchors docking at the ICH or independently and halting at PTU boundaries. This process creates multiple loops that connect different PTU TSSs, converging to the ICH as a shared physical space among chromosomes. While we cannot rule out extrusion-independent loop formation, simple collisions among TSSs would produce loops without extrusion signatures, such as Hi-C stripes and fountains. Our data support a DAC4-regulated loop-extrusion model.

### Loop formation is required for efficient transcription initiation

The loop-anchored TSSs at the ICH suggest a model in which loop anchors function to centralize sites of polymerase loading and recycling (**Fig. 5A**). This arrangement could optimize efficiency by concentrating the transcription machinery into fewer spatial clusters rather than distributing it across isolated genomic sites at each PTU’s TSS. We showed that DAC4 is a nuclear protein involved in protein acetylation ^37^. We performed quantitative analysis of protein acetylation by mass spectrometry in DAC4 KO compared to WT *L. mexicana,* revealing increased acetylation of histone H2A at K125 and K127 (H2AK125ac/K127ac), and H2B.V at K5 (H2B.VK5ac) (**Fig. 5B**). Notably, acetylated H2A.Z and H2B.V are enriched at TSSs ^23,24,28,39^. They are associated with BDF recruitment to TSSs ^24–26^ (**Fig. 2A and 3A**) and RNAP II transcription ^25^, and in *L. mexicana,* BDF5 binds to both H2A.Z and H2B.V, but also to SCC2 ^25^. Hence, acetylation of these histones may affect loop formation and recruitment of the transcription machinery at TSSs.

**Fig. 5.**
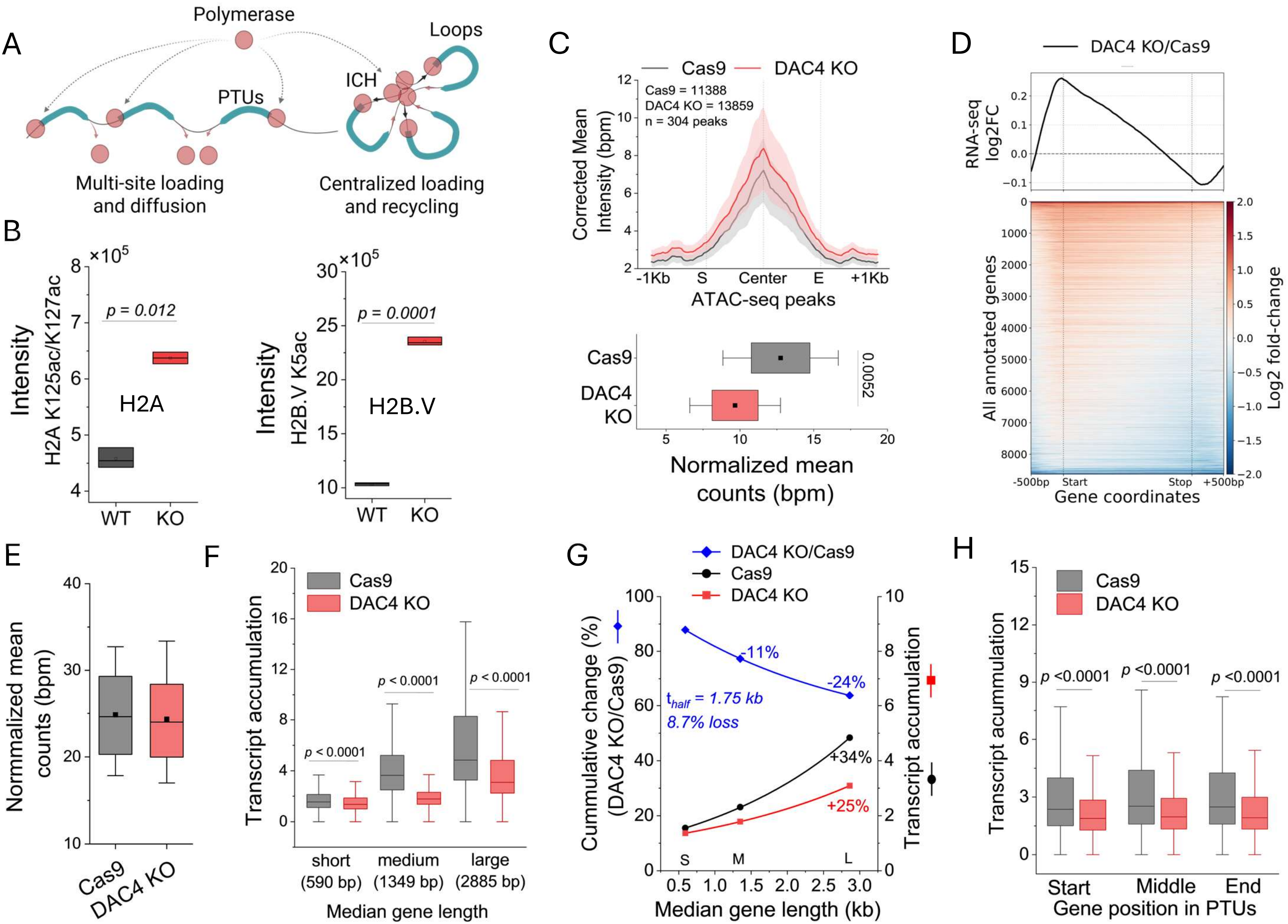
Loop formation is required for efficient transcription initiation. **A**) Diagram of two potential mechanisms for transcription initiation without and with loops. **B**) Quantification of H2A and H2B.V acetylation in WT and DAC4 KO cells measured by mass spectrometry. **C**) Quantification of cumulative ATAC-seq peak (top) and transcript accumulation at the peaks. ATAC-seq peak area is indicated. Peak mean intensity was calculated from peak coverage and corrected for sequencing depth to remove noise in peak-area calculations. S, start; E, end of peaks. **D**) Profile of fold change (FC, log2) for all transcripts from normalized 50 bp bin counts comparing DAC4 vs Cas9. Gene length was scaled to 100% bins to ensure alignment across genes. A 500 bp upstream and downstream coding sequence are shown (i.e., 5’ and 3’ untranslated regions, respectively). The top panel shows a line plot of mean log2 FC, and the bottom heatmap shows all RNAPII-coding genes. **E**) Normalized mean counts of all 3’ untranslated regions. **G**) Calculation of transcript accumulation per gene length. Genes were grouped as small (mean 590 bp), medium (mean 1349 bp), and large (mean 2885 bp). **G)** Calculation of cumulative transcripts per gene length and the cumulative change comparing DAC4 KO to Cas9. t*_half_* equals the average gene length at which DAC4 KO cells show half of the transcript accumulation compared to Cas9 cells. **H)** Calculation of transcript accumulation over all genes per their position within a PTU. The beginning and end represent the first and last quartiles, respectively. Figures B, C (lower panel), E, F, and H show box plots with the median (horizontal bar), mean (circle), IQR (box), and outliers (whiskers). *P-*values < 0.0001 are shown as *p* < 0.001; otherwise, values are shown. Data shown are from three biological replicates.

ATAC-seq showed a slight increase in the combined peak area in DAC4 KO compared to Cas9 (**Fig. 5C**), but no difference in the number of peaks (**Fig. 3A, Data S3)**, indicating that DAC4 KO does not disrupt chromatin accessibility at TSSs. However, RNA-seq showed ∼25% fewer transcripts at the ATAC-seq peaks in the DAC4 KO than in Cas9 cells (**Fig. 5C**), indicating decreased RNAP II at these sites. To analyze changes in gene expression, we compared mRNA accumulation across both gene strands in DAC4 KO and Cas9. We observed steady transcriptional decay (slope = -0.008) across gene sequences (**Fig. 5D**), suggesting decreased transcription along the coding sequences. Analysis of 3’ untranslated regions (500 bp sequences) showed similar RNA levels in both Cas9 and DAC4 KO cells, ruling out defects in RNA processing in DAC4 KO cells (**Fig. 5E**). If RNAP II transcription efficiency is decreased through the coding regions in DAC4 KO cells, we reasoned that the decay defect would be proportional to gene length (i.e., fewer transcripts per kb). The calculated transcription efficiency showed a gradual increase in read accumulation proportional to gene length in Cas9, but a significant decrease in DAC4 KO cells (**Fig. 5F**). This reflects a higher transcript accumulation rate in Cas9 cells compared to DAC4 KO (**Fig. 5G**), with a cumulative decrease reaching ∼24% in DAC4 KO cells. This decay could reflect either the polymerase’s inability to efficiently load and recycle over TSSs or a polymerase processivity defect in DAC4 KO cells. A processivity defect would result in a ∼90% decrease in transcription at the end of a standard PTU containing 25 genes. In contrast, a functional polymerase that cannot efficiently load/recycle would result in decreased but uniform transcription across PTUs. Quantification of transcript abundance across all genes throughout PTUs showed a uniform ∼25% transcript decrease in DAC4 KO across PTUs compared to Cas9 (**Fig. 5G**), which are similar values to those at TSSs (**Fig. 5C)**. The results are consistent with a model in which ineffective polymerase loading and recycling affect transcription efficiency.

Because the protein acetylome did not reveal changes in acetylation of RNAP II subunits (**Table S4**)^37^ the transcriptional phenotype likely results from alterations in chromatin 3D organization rather than a direct effect on RNAP II. Loop-clustered TSSs may facilitate RNAP II loading and its recycling through the loops. This chromatin organization may favour the recruitment or the local accumulation of chromatin factors required for polymerase loading at TSSs, which may be lost or diluted when loops are disrupted. Loops’ association with the ICH may concentrate transcription and RNA-processing factors, further supporting efficient gene expression.

## Discussion

The *L. mexicana* 3D genome architecture evolved to optimize gene expression compensating for the lack of canonical gene-specific promoters. Chromosomes fold into numerous loops that join TSSs of multiple PTUs, creating a shared polymerase-loading site that enhances gene expression. Strikingly, this is not a feature of a single DNA segment as seen in some eukaryotes ^2^, but of all chromosomes, with TSSs co-interacting in space via loop anchors. Furthermore, TSSs interact with the ICH loci, a single locus on each chromosome that makes strong contacts with all other chromosomes, creating a shared physical space within the nucleus. This chromosome loop organization supports a model in which RNA polymerases load at TSSs, transcribe the PTUs, and loop back to the TSS to reinitiate transcription, increasing gene expression efficiency. This organization might also enhance RNA processing by localizing the splicing and RNA stability/degradation machinery in a centralized place, likely creating an RNA transcription-and-processing factory. This organization is regulated by DAC4, implying that protein acetylation regulates both loop formation and ICH assembly and likely coordinates the protein interactions involved in chromatin organization and gene expression.

We found that loop anchors correlate with ATAC-seq open chromatin sites and BDF5 at the TSSs. DAC4 deacetylates H2A and H2B.V, both of which have increased acetylation in DAC4 KO cells. H2A is present along gene-rich nucleosomes ^24,28^ whereas H2B.V localizes at the PTU TSSs ^28^. Their increased acetylation might affect recruitment of chromatin-binding factors, such as bromodomain proteins. BDF5 is a TSS-associating factor that, in *L. mexicana*, is involved in RNAP II recruitment for gene transcription ^25^. Although we show here that the BDF5 chromatin-binding sites correlate with loop anchor sites, BDF5’s direct involvement in loop formation needs further investigation. *T. brucei* orthologs, HDAC1 and BDF2, are also associated with TSSs ^26^, and we showed that both HDAC1 and BDF2 associate with chromosome compartment boundaries ^11^, suggesting their role in chromatin 3D organization. DAC4 may regulate the recruitment of factors at PTU boundaries required for loop formation and ICH assembly via histone acetylation/deacetylation. Notably, *L. mexicana* BDF5 was found to associate with SCC2 ^25^. SCC2 interacts with structural maintenance of chromosomes 3 (SMC3) for cohesin loading onto DNA in yeast, and SMC3 acetylation blocks cohesin loading ^40,41^. Hence, one potential mechanism is that DAC4 regulates loop formation through histone acetylation, thereby influencing the recruitment of loop-forming machinery to chromatin.

The protein acetylome of DAC4 KO also showed changes in acetylation of nucleosome assembly proteins, spindle pole body proteins, chromosome passenger complex proteins, cell division kinases, and transcription factor-like proteins (**Table S4**) ^37^; all of which might contribute to loop formation and ICH assembly. *L. mexicana* also has nuclear DAC3 and DAC5 ^37^. These proteins do not seem to effectively compensate for the lack of loops or ICH in DAC4 KO cells, nor for the deacetylation of H2A or H2B.V, implying that these nuclear deacetylases might have evolved specialized regulatory functions in *L. mexicana*.

We found that loops extend from PTU boundaries in both convergent and divergent strands and halt at the next boundary. No CTCF has been identified in this organism (thus far), suggesting alternative mechanisms may halt loop formation. Although transcription might provide a motor force for loop formation ^7–9^, DAC4 KO cells remain transcriptionally active, suggesting that transcription alone cannot generate the observed loops. While further work is needed to determine cohesin or condensin roles in loop formation in *L. mexicana*, the characteristic stripes and fountains observed in the Hi-C data and the association of cohesin loader SCC2 with BDF5 ^25^ suggests a loop-extrusion mechanism. Interestingly, about a third of loops in mammals are CTCF-independent ^3,10^, raising the question of whether mechanisms operating in *L. mexicana* might occur in mammals, and whether histone deacetylases might also regulate loop formation in other eukaryotes. The existence of potentially distinct mechanisms for loop formation is further underscored by the fact that TADs are not disrupted in DAC4 KO cells. Notably, ∼50% of mammalian TADs are cohesin-CTCF independent ^3,5,7,9^. We previously showed that in *T. brucei* TAD formation depends on the expression of a phosphatidylinositol phosphate 5-phosphatase ^11^, which also controls chromosome compartment assembly, supporting divergent machinery regulating 3D genome organization in these parasites.

Our Hi-C data and 3D models indicate that while loop anchors typically dock into the ICH during formation, loops can also form independently and merge with it afterward (**Fig. 4G**). Although the mechanisms mediating loop anchor-ICH interactions are unknown, one compelling hypothesis is that local enrichment of transcription and RNA processing machinery drives phase-separated condensate formation ^42,43^, drawing loop anchors to coalesce with the ICH. Loops are likely dynamic structures, and their dynamic formation and dissolution, tethering the ICH or at distal locations, may confer variable transcriptional levels to the enclosed genes. Loops anchored to the ICH might promote efficient RNA polymerase loading and recycling to TSSs, supporting robust transcription and RNA processing. Conversely, unlooped chromatin, or chromatin folding independent of the ICH, might exhibit reduced polymerase recruitment at TSSs and less efficient RNA processing due to diluted machinery. While these features cannot be dissected from bulk Hi-C, single-cell Hi-C will help elucidate these mechanisms. This genomic organization could explain variations in the selective expression of subsets of variant antigen genes from distinct loci observed in *Trypanosoma cruzi* ^44^ and *Trypanosoma congolense* ^45^, as well as developmental variations in gene expression in Leishmania observed in single-cell transcriptomics ^46^. The regulated association of distal chromatin loci by loops has also been observed in eukaryotes ^2,4^, as occurs with the beta-globin genes ^2^ or the active expression site and splice leader array in *T. brucei* ^47^. Hence, nuanced levels of gene regulation may occur in *L. mexicana* (and perhaps other kinetoplastids) through 3D chromatin regulation, contrasting with the lack of canonical promoter-gene regulatory mechanisms.

Although DAC4 KO cells grow at rates similar to those of Cas9 and WT cells *in vitro*, they show decreased macrophage infectivity and reduced parasite burden in mice ^37^, indicating that loop formation impacts *L. mexicana* infectivity. Deacetylase inhibitors have been developed against several diseases, including parasitic infections ^48,49^. Collectively, our findings open new avenues for understanding the fundamental mechanisms underlying loop formation and the regulation of gene expression in eukaryotes, as well as for exploring evolutionary divergence in this machinery for developing new antiparasitic drugs.

## Methods

### Cell lines and culture

*L. mexicana* MNYC/BZ/62/M379 wild-type and mutant cell lines expressing Cas9 and T7 polymerase ^31^ were maintained in M199 medium (GIBCO) supplemented with 40 mM HEPES; 0.1 mM adenine; 5 μg/mL hemin; 4.2 mM sodium bicarbonate; antibiotics penicillin (100 U/mL) and streptomycin (100 µg/mL); and 10% (vol/vol) fetal bovine serum (FBS) at 26 °C. The DAC4 KO and DAC4 ab cell lines were generated using the Cas9/T7 cell line. The DAC4 KO and DAC4 ab cell lines were generated using the Cas9/T7 cell line ^37^, as previously described. The null mutant cell lines were validated by genome sequencing ^37^. The DAC4 KO cell line was cultured in M199 medium/10% FBS containing 50 µg/ml puromycin, and the DAC4 ab was cultured in M199 medium/10% FBS containing 50 µg/ml puromycin and 5 µg/ml G418.

### Hi-C library preparation

*L. mexicana* promastigote culture (30 mL) was grown at 1×10^6^ for 48 hours to a cell density of 1×10^7^ (mid-log phase). Cells were harvested by centrifugation at 3,374 xg for 5 minutes. Cells were washed with warm 1x phosphate-buffered saline (PBS, 100 mM sodium phosphate dibasic anhydrous, 100 mM sodium phosphate monobasic anhydrous, 145 mM sodium chloride) twice. The cells were fixed in 1% paraformaldehyde (Sigma) in PBS with continuous shaking at room temperature for 10 minutes, then quenched with 128 mM glycine at room temperature (RT) for 5 minutes, followed by 15 minutes of incubation on ice. Disuccinimidyl sulfoxide (DSS) (ProteoChem) dissolved in dimethyl sulfoxide (DMSO) (Sigma) was added at 0.1 mM to the cell suspension. The mix was incubated for 40 minutes with gentle shaking at 37°C. The reaction was quenched with 400 mM glycine and incubated for 15 minutes at RT. Cells were spun down at 3,374 xg, resuspended in 1 mL PBS with 0.05% BSA, and transferred to a 1.7 mL Eppendorf tube. Cells were centrifuged at 2,152 xg; pellets were stored at -80 ^◦^C. Pellets were defrosted on ice and processed for Hi-C, adapted from ^11^. Briefly, cells were lysed, and nuclear pellets were extracted and digested in NEB Buffer 2 with 100 units of *Mbo* I (New England Biolabs) at 37°C overnight with rotation. After *Mbo* I heat inactivation at 62°C for 20 minutes, DNA ends were filled with 1 mM 14-biotinylated dATP (Thermo Fisher Scientific) and 10 mM dCTP, dGTP, dTTP with 50 units DNA polymerase I Klenow fragment (New England Biolabs) for 4h at 23°C. DNA ends were ligated with 4,000 units of T4 DNA ligase (New England Biolabs) at 16°C overnight, shaking at 80 rpm. Lysate was digested with 1.1 mg of proteinase K (New England Biolabs) at 63°C for 4h, and DNA was extracted by phenol:chloroform:isoamyl alcohol (25:24:1, v/v) method. The DNA was sonicated using a Covaris M220 ultrasonicator (50 peak incidence power, 20% duty factor, 200 cycles per burst, time 180 seconds). DNA fragments ranging from 100-450 bp were size selected from 1% agarose gel/TBE, end-repaired and A-tailed with Ultra II End Prep kit (New England Biolabs) and DNA-sequencing library prepared with NEBNext oligos for Illumina (New England Biolabs). Libraries were sequenced on an Illumina NovaSeq X Plus at GenomeQuébec Inc.

### Genome assembly

Oxford Nanopore (ONT) reads for *L. mexicana* M379 (PRJNA853937; SRR20123517; 378,403 reads, 2.30 Gb, mean length 6,070 bp, median Q9) were quality-checked with NanoPlot and filtered with NanoFilt ^50^ (≥Q7, ≥1,000 bp). Illumina paired-end reads (SRR21208582) were used for polishing, gap filling and error correction. Filtered ONT reads were also corrected with Ratatosk v0.1 ^51^ using the Illumina reads (1.89 Gb; mean 7,621 bp). Reads were assembled with Flye v2.9 ^52^ (--nano-raw). The assembly was polished once with Racon v1.5.0 ^53^, using minimap2 v2.28 alignments ^54^ (map-ont). It was then polished with four rounds of Pilon v1.24 ^55^, using Illumina reads mapped with BWA-MEM v0.7.17 ^56^ and processed with SAMtools v1.18^57^. Hi-C reads from three biological replicates were mapped with BWA-MEM v0.7.18 (-5SP) and filtered with SAMtools (-F 3844 -q 10). They were converted to BED with BEDTools v2.31.0 ^58^ and used for scaffolding with SALSA2 ^59^. SALSA2 was run with MboI (GATC) and misassembly detection to address chimeric contigs at rDNA repeats. Scaffolds were first ordered against the *L. mexicana* U1103 reference (TriTrypDB-68) with NGSEP AssemblyReferenceSorter ^60^ (-rcp 2). They were then ordered, oriented and joined (100 N spacers) against the chromosome-only M927 c9t7 reference with RagTag v2 ^61^; the reference chromosomes were extracted with seqtk ^62^. Gaps were filled with ABySS-Sealer ^63^ (ABySS v2; 40 GB Bloom filter; k = 60, 80, 100). Up to four further Pilon rounds followed, with 1,394 corrections in round 1. Zero-coverage regions longer than 100 bp were identified with BEDTools genomeCoverageBed. These regions and the N-gaps were plotted for the 40 largest scaffolds. A de novo repeat library was built with RepeatModeler v2.0.7 ^64^ (-LTRStruct). The genome was soft-masked with RepeatMasker v4.2.1 ^65^ (-xsmall, GFF output). The scripts used for this analysis are available at Zenodo (https://zenodo.org/records/24838880).

### Genome structural and functional annotation

Annotation (49 sequences; 31.43 Mb) was performed on GenSAS v6.0 ^66^, with <u>EvidenceModeler</u> v1.1.1 ^67^ integrating four lines of evidence: 1) Augustus v3.4.0 ^68^ (Toxoplasma model, with U1103 TriTrypDB-68 proteins as hints); 2) GeneMarkES v4.48 ^69^; 3) RNA-seq alignments (SRR27470197; HISAT2 v2.2.1) ^70^, and 4) BLASTn v2.12.0 ^71^ hits against RefSeq protozoa (E ≤ 1×10⁻⁵⁰). Models were refined with PASA v2.4.1 ^72^ using *L. mexicana* ESTs. Proteins were searched with BLASTp v2.12.0 ^71^ (BLOSUM62; E ≤ 1×10⁻⁸ for RefSeq) and DIAMOND v2.0.11 ^73^ (fast mode). Both searched three databases: RefSeq protozoa, *L. mexicana* U1103 and *L. major* Friedlin (TriTrypDB-68). Domains were annotated with InterProScan v5.53-87.0 ^74^ and Pfam ^75^. Signal peptides were predicted with SignalP v5.0b ^76^ and targeting signals with TargetP v2.0 ^77^. The following features were also annotated: ORFs with GETORF (EMBOSS) ^78^, rRNAs with RNAmmer ^79^, simple sequence repeats with SSR Finder, tRNAs with tRNAscan-SE ^80^. We used base J ChIP-seq ^29^ (SRR353517, SRR353518) and KKT1 ChIP-seq reads (PRJEB21722; ERR2030267/ERR2030268) to identify transcription termination and centromeres, respectively. Unique reads (MAPQ ≥ 22) were retained and deduplicated with Picard v3.1.0 ^81^. Peaks were called with MACS2 ^82^ (--nomodel, extsize 200, q < 0.05), and log₂(ChIP/Input) tracks were generated with deepTools bamCompare ^83^ (BPM, 50 bp bins). Strand-specific RNA-seq reads were mapped with HISAT2 (--rna-strandness RF), and per-strand depth was binned into 1 kb windows. A strand switch was called where one strand fell below 10% of its local median while the other exceeded 10% of its own, for ≥3 consecutive bins. Strand-switch regions were classified as divergent or convergent. PTUs were defined as co-directional intervals ≥10 kb with ≥5× coverage. Boundaries were validated by co-occurrence (within ≤10 kb) with tRNA genes, 5.8S rRNA loci, ATAC-seq and Base J peaks. Chromosome copy numbers were calculated as described before ^44^.

### Hi-C contact extraction and matrix generation

Paired-end reads were trimmed with Trimmomatic v0.39 ^84^. Illumina adapters were removed with ILLUMINACLIP using the TruSeq3-PE adapter set (2 seed mismatches, palindrome clip threshold 30, simple clip threshold 10, minimum adapter length 2, keepBothReads). The first two bases of each read were removed (HEADCROP:2), and reads were cut where the mean quality in a 4-base sliding window fell below 5 (SLIDINGWINDOW:4:5). Only read pairs in which both mates passed trimming were used downstream. Trimmed read pairs were aligned to the *L. mexicana* M379 assembled genome (this work) with BWA-MEM v0.7.17 ^85^ using the -5SP options: -5 reports the 5′-most alignment of a split read as primary, and -S and -P turn off mate rescue and pairing. Alignments were converted to BAM, coordinate-sorted and indexed with SAMtools v1.18 ^57^. Contact pairs were extracted from the BWA-MEM alignments with pairtools v1.1.3 ^86^ (primary reads, mapQ ≥ 1). Alignments were parsed into pairs with pairtools parse and --walks-policy all, sorted with pairtools sort, and PCR and optical duplicates were removed with pairtools dedup (default settings). Deduplicated pairs were binned into 1 kb contact matrices with cooler v0.10.4 ^87^ (cooler cload pairs). The matrices were then coarsened to 5 kb resolution with cooler coarsen (factor 5). All further analysis used the 5 kb matrices, unless otherwise indicated.

### Matrix balancing, replicate merging and depth normalization

Each replicate’s 1 kb and 5 kb matrix were balanced with the Knight–Ruiz (KR) algorithm ^88,89^, using hicCorrectMatrix from HiCExplorer v3.7.6 ^90^. Before balancing, bins were filtered by their total contact counts. Bins with a median-absolute-deviation z-score below −1.5 or above 5 were masked (--filterThreshold −1.5 5). The three KR-balanced replicates of each condition were summed with hicSumMatrices, giving one matrix per condition. Merged matrix was scaled to the sequencing depth of the condition with the fewest contacts. The scaling factor for each condition *c* was: f_c = S_min / S_c, where S_c is the total contact sum of condition *c* and S_min is the smallest total sum among the six conditions. Scaling was done with hicNormalize --normalize multiplicative. Unplaced scaffolds were removed, keeping only the 34 assembled chromosomes (LmxM379c_chr.01–34). This was done with hicConvertFormat (--chromosome, --load_raw_values). The resulting depth-matched, KR-balanced 1 kb and 5 kb matrices were used for all comparisons between conditions. All steps ran as SLURM batch jobs on a high-performance computing cluster with Python 3.11. Total contact sums were computed from the .cool files with h5py and NumPy ^91^. Statistical comparisons used statsmodels ^92^. The scripts used for this analysis are available at Zenodo (https://zenodo.org/records/24839410).

### Interchromosomal contact quantification and enrichment analysis

Trans chromosomal contacts were extracted from KR-range-normalized Hi-C contact matrices stored at 5 kb resolution for all 34 chromosomes of *Leishmania mexicana* M379 across four experimental conditions (WT, CAS9, DAC4, DAC4_ab). For each condition, contacts were summed across all 561 possible chromosome pairs. To assess whether observed contacts between any given pair exceeded the expectation based on chromosome size alone, a size-proportional null model was applied. The expected number of contacts between chromosomes A and B was computed as: *E(A,B) = Nₜᵣₐₙₛ × (Lₐ × L₃) / G²*, where *Nₜᵣₐₙₛ* is the total number of trans contacts in that condition, *Lₐ* and *L₃* are the lengths of chromosomes A and B in base pairs, and *G* is the total genome size. Contact enrichment was expressed as the log₂ fold change: *log₂FC = log₂ [(observed + 1) / (expected + 1)]*. Positive values indicate that a chromosome pair contacts more frequently than predicted by their sizes; negative values indicate depletion. Statistical significance was assessed using a chi-square test (χ² = (O − E)² / E, df = 1), and *p*-values were adjusted for multiple comparisons within each condition using the Benjamini-Hochberg false discovery rate procedure (561 tests per condition).

### Size-bias correction and row-normalized contact enrichment

Because raw contact counts scale with chromosome length even after size correction in the null model, a row-normalization procedure was applied to remove residual size bias prior to spatial inference. For each chromosome A, contacts to all partner chromosomes were divided by A’s total trans contact count, converting absolute counts to contact proportions: *frac(A → B) = contacts(A, B) / Σ₃ contacts(A, B).* The fraction matrix was symmetrized by averaging both directions, frac_sym (A,B) = [frac(A → B) + frac(B → A)] / 2, and log₂ fold change relative to the genome-wide mean fraction was computed as log₂FC(A,B) = log₂[frac_sym(A,B) / *f̄*] where *f̄* is the grand mean of all off-diagonal elements. This formulation renders chromosomes of different sizes directly comparable, as enrichment reflects contact preference relative to the genome average rather than absolute interaction frequency. The scripts are available at Zenodo (https://zenodo.org/records/17137452).

### Inference of nuclear chromosome organization by metric multidimensional scaling

To infer the spatial arrangement of chromosomes within the nucleus, metric multidimensional scaling (MDS), also referred to as Principal Coordinate Analysis (PCoA), was applied to the row-normalized log₂FC matrix computed for each condition. Enrichment values were first converted to a pairwise distance metric by subtracting each value from the matrix maximum: *d(A, B) = max(log₂FC) − log₂FC(A, B),* such that highly enriched chromosome pairs receive small distances, reflecting inferred physical proximity, and depleted pairs receive large distances. The distance matrix was double-centred using the standard centering matrix H = I − (1/n) 11ᵀ, producing the matrix B = −1/2 · H · D² · H, which was then decomposed by eigen analysis. Two-dimensional chromosome coordinates were extracted from the eigenvectors corresponding to the two largest positive eigenvalues, each scaled by the square root of its eigenvalue. The percentage of variance explained by each dimension was calculated as the ratio of that eigenvalue to the sum of all positive eigenvalues. The analysis was performed independently for each experimental condition, yielding a nuclear organization map per condition in which chromosomes with preferential mutual contacts are positioned in closer proximity.

### Identifying compartments, loops, stripes, and topologically associating domains

Compartments were identified using HiCExplorer with hicPCA, and compartment interactions were analyzed with Pentad (scripts available at https://zenodo.org/records/25106426). Loops were identified using hicDetectLoops and an in-house script, Hanna’s hula loop (HHL, available at https://zenodo.org/records/25106616). hicDetectLoops was run on a 5 Kb resolution matrix, using a maxLoopDistance equal to the size of *L. mexicana*’s largest chromosome, a window size of 2, a peakWidth of 1 and a *p-*value of 0.05. HHL was run on a tab-separated values file produced for each chromosome using cooler dump from a 5 Kb resolution matrix. HHL examines each chromosome individually and establishes the median contact score for each bin, discarding bins with contact scores < 5% or > 99%. The remaining bins are then evaluated iteratively to identify high contact scores between bins as potential loop anchor pairs. We set the minimum loop size to 10% of the chromosome length and established a local power-decay curve for each bin to identify adjacent bins that show enrichment solely from spatial proximity as potential artifacts. HHL then evaluates global power decay by averaging contacts between all bins at a given distance and builds a global decay curve of inter-chromosomal contact. The global decay curve assesses the relative contact intensity between a pair of bins, identifies potentially missed distant bins with loop anchors, and excludes nearby bins whose high contact score may produce a false-positive pair of loop anchors. The z-score was calculated as the log2 of a bin’s contact score divided by the expected score determined from the global decay curve of all bins at similar distances. The median contact score was subtracted from the log2 score, and that value was divided by the standard deviation (1.4826 * the median absolute deviation). The z-score was used to calculate the *p*-value, determine which loops were statistically significant, and calculate the Benjamini–Hochberg false discovery rate (q-value). Stripes were identified using the StripePy tool ^93^with matrices at 5,000 Kb resolution and the parameters --min-chrom-size 300000 --max-width 25000 --k-neighbour 2 --loc-trend-min 0.1 --loc-pers-min 0.20 --glob-pers-min 0.025. To evaluate physical interactions between chromatin stripes and inter-chromosomal contact hubs (ICHs) in Hi-C contact maps, validated stripe coordinates identified by Stripepy were intersected against ICH coordinates within a 20 kb spatial window using raw contact matrices stored in Cooler format. For intra-chromosomal (*cis*) contacts, peak interaction intensities between stripe anchor midpoints and their home-chromosome ICH were compared against a local flanking background window shifted horizontally from the ICH; interactions exceeding 1.5x the local background mean were scored as positive contacts. To avoid power-law distance-decay bias near the main diagonal, *cis* contacts were evaluated against a matched random off-chromosome background control. For inter-chromosomal (*trans*) contacts, peak interaction intensities between stripe anchors and *trans*-ICHs were evaluated against a global threshold set at 1.5x the genome-wide median non-zero contact noise baseline, using randomly sampled non-ICH coordinates on the target chromosomes as negative controls. Statistical enrichment over random expectations was determined using two-sided Fisher’s exact tests. The scripts used for this analysis are available at Zenodo (https://zenodo.org/records/25106321).

TADs were identified using hicFindTADs ^90^ using a 5 Kb resolution matrix, a delta of 0.005, a threshold of 0.05, minimum and maximum depth of 3 times the matrix resolution and 10 times the resolution, respectively, and steps equal to the matrix resolution. Multiple parameters were tested, including matrix resolutions of 1 Kb, 5 Kb, 20 Kb, and 50 Kb and thresholds of 0.001, 0.01, and 0.05, and results are reported with 5 Kb and a threshold of 0.01. The scripts used for this analysis are available at Zenodo (https://zenodo.org/records/24839410).

### Genome 3D models

3D model of *L. mexicana* genome was developed by adapting the Chrm3D pipeline ^94^. Briefly, we used a normalized-scale Hi-C matrix at 5 kb resolution (cooler format) with 5000 bp as bead size. To ensure uniform bin sizes required for downstream non-central hypergeometric distribution (NCHG) analysis, terminal partial bins at chromosome ends were extended to the nearest 5Kb boundary, with contact scores normalized proportionally to actual bin size using the formula: *score_normalized = score × (5000/len₁) × (5000/len₂)*, where len₁ and len₂ represent the original bin lengths. Self-interactions were removed prior to analysis. Hi-C matrix was split into cis and trans contact matrices. Statistically significant chromatin interactions were identified using the NCHG ^95^. Intra-chromosomal contacts were tested with a minimum genomic distance of 20 kb (two bead lengths), while inter-chromosomal contacts were tested using the inter-chromosomal mode (-i flag). Raw NCHG output was filtered with log ratio ≥ 2 and Benjamini-Hochberg false discovery rate (FDR) ≤ 0.01. Significant intra- and inter-chromosomal contacts were converted to GTrack format. Additional edges were added to the gtrack file based on loop coordinates. Loop coordinates were weighted based on their Hi-C interaction matrix and added to the gtrack file. Chrom3D was run using the gtrack file with occupancy (-y) 0.15, radius (-r) 2.5 and iterations (-n) 3000000. The generated 3D model was visualized using UCSF ChimeraX version 1.12. To resolve the stepwise spatial relationship between loop folding and ICH docking, 1,000 three-dimensional genome structures sampled every 3,000 iterations across a 3,000,000-step Monte Carlo simulation in Chrom3D (.cmm format) were analyzed. Loop anchors and ICH coordinates were mapped to their corresponding 5 kb chromatin beads, and physical contact thresholds were scaled dynamically to 3.5x the simulation bead radius (0.0998 simulation units; ∼99.8 nm, using a 1,000 nm nuclear radius). In each model, 3D Euclidean distances were computed between paired loop anchors and between loop anchors and their intra-chromosomal ICH coordinates to classify every locus into one of four conformational states: 1) closed loop at the ICH, 2) closed loop independent of the ICH, 3) open loop with one anchor tethered to the ICH, or 4) unformed structures (i.e., non-resolved structures). Overall ICH contact enrichment (state 1 + 3) was validated against a 10-bead averaged intra-chromosomal random background control using a two-sided Wilcoxon signed-rank test, while differences across the three active conformational states (i.e., models with resolved structures) were evaluated using an omnibus Friedman test followed by pairwise Wilcoxon signed-rank post-hoc comparisons. The scripts used for this analysis are available at Zenodo (https://zenodo.org/records/25106470, https://zenodo.org/records/25106321).

### ATAC-seq library generation

For each ATAC-seq, a total of 1×10^7^ parasites were harvested by centrifugation at 3,374 xg for 5 minutes at RT and washed twice with 1x PBS. Nuclei were isolated as described ^96^. The washed cell pellet was resuspended in 50 µL ice-cold lysis buffer (10 mM Tris-HCl [pH 7.4], 10 mM NaCl, 3 mM MgCl_2_, 0.1% NP-40, and 0.01% digitonin), and incubated on ice for 10 minutes.

Crude nuclei were pelleted by centrifugation at 2,152 xg for 10 minutes at 4°C. The supernatant was carefully removed, and the nuclear pellet was resuspended in 50 µL of transposition reaction mix containing 25 µL of 2xTD Buffer, 2.5 µL of hyperactive Tn5 Transposase (Illumina), and 22.5 µL of nuclease-free water. The tagmentation reaction was incubated at 37°C for 30 minutes with continuous, gentle agitation. Tagmented genomic DNA fragments were purified using a DNA clean-up kit (New England Biolabs) according to the manufacturer’s instructions. Purified tagmented DNA fragments were amplified (12 cycles) via PCR using dual-index primers. Library DNA was purified using NucleoMag® B-Beads (Macherey-Nagel) at a ratio of 0.8:1 to remove primer dimers. Library distribution and quality were assessed using an Agilent 2100 Bioanalyzer (Agilent), and quantified using a Qubit Fluorometer (Life Technologies). Cleaned libraries were pooled, multiplexed, and subjected to paired-end high-throughput sequencing (2×150 bp) on an Illumina NovaSeq. Bowtie2 was used to align all ATAC-seq reads to the *L. mexicana* genome. Picard was used to mark duplicate reads in the dataset, and samtools was used to exclude all duplicates, single reads, and reads with mapping quality <30. AlignmentSieve was used to correct any shifts in reads caused by transposase. Broad ATAC-seq peaks were identified using MACS2 callpeaks, and MACS2 bdgcmp was used to determine fold enrichment and - log10 *p*-values. Files for all replicates were converted to bigWig format, and peak correlation between samples was assessed using wigCorrelate. MACS2 was used to call peaks for pooled replicates with a q-value cutoff of 0.01. intersectBed was used to determine which ATAC-seq peaks were kept, based on whether all replicates had a peak at the same site with at least 50% of the intensity of other peaks.

### RNA-seq computational analysis

Paired-end RNA-seq reads (PRJNA1062791 and PRJNA1312851) *L. mexicana* wild type, the T7/Cas9 parental line, and DAC4 KO were quality-checked with FastQC v0.12.1. Adapters and low-quality bases were removed with Trimmomatic v0.39 ^84^ using TruSeq3-PE-2 adapters (ILLUMINACLIP:2:30:10:2:keepBothReads, LEADING:3, TRAILING:3, SLIDINGWINDOW:4:15, MINLEN:36). Trimmed reads were aligned to the *L. mexicana* M927 c9t7 genome (this work) with HISAT2 v2.2.1 ^70^ using the --dta, --no-mixed and --no-discordant options. Alignments were sorted and indexed with SAMtools v1.20 ^57^. Coverage tracks were generated with deepTools bamCoverage ^83^ in 50 bp bins and normalized to bins per million (BPM). Only primary paired reads with mapping quality ≥ 1 were counted, and reads were extended to the fragment length. Replicates of each null mutant cell line were averaged with deepTools bigwigCompare. Coverage profiles were plotted with pyGenomeTracks. Transcript enrichment at specific loci or across PTUs was analyzed by comparing DAC4 KO vs. its parental cell line, Cas9/T7. Transcript accumulation was calculated as the ratio of 3’ to 5’ of the gene, with the 5’ and 3’ ends defined as the first and last 22 percentiles of the gene body. The data compare all mRNAs encoding genes.

### Use of Artificial Intelligence (AI)

Throughout the computational analysis, large language models (LLMs) Claude (Anthropic; Claude Opus 5.5) and Gemini 4 Hydrogen (Google) were used to help troubleshoot Python scripts for data mining and analysis. The authors reviewed and validated all AI-suggested code. The scripts, including the AI-assisted code, are available on Zenodo. LLMs were not used for primary data analysis, text writing, or interpretation of results.

## Acknowledgments

This research was partly enabled by computational resources provided by Calcul Quebec (https://www.calculquebec.ca/en/) and the Digital Research Alliance of Canada (alliancecan.ca).

## Author contributions

MK generated Hi-C libraries, analyzed Hi-C data (including chromosome compartments and interchromosomal interactions), and generated 3D genome models. LCS assembled and annotated the *L. mexicana* genome. LCS analyzed Hi-C data from alignment to contact counts, normalization, chromosome-size correlations, and TADs. HCI analyzed the Hi-C data (including loop and TAD identification) and performed ATAC-seq data analysis. LCS and HCI performed ChIP-seq analysis. ABL and TRF generated the ATAC-seq data. SM generated *L. mexicana* DAC4 KO and DAC4 ab cell lines. NM supervised the generation of *L. mexicana* mutants and the ATAC data. NM obtained funding for the work. IC analyzed the Hi-C and RNA-seq. IC supervised the Hi-C data and the computational analysis of Hi-C, ATAC-seq, and RNA-seq, and secured funding for the work. MK, LCS, HCI and IC wrote the manuscript. All authors read and reviewed the manuscript.

## Data and code availability

The raw Hi-C sequencing data generated in this study have been deposited in the NCBI Sequence Read Archive (SRA) under BioProject accession number PRJNA1572505. The *L. mexicana* genome and annotation generated in this work are available at Zenodo (https://zenodo.org/records/25250631). All codes are available in Zenodo (https://zenodo.org/records/17137452, https://zenodo.org/records/17137452, https://zenodo.org/records/24839410, https://zenodo.org/records/24843079, https://zenodo.org/records/25106321, https://zenodo.org/records/25106616, https://zenodo.org/records/25106470, https://zenodo.org/records/25106502, https://zenodo.org/records/25106426; https://zenodo.org/records/24838880).

