## Supplementary material for "DAC4-regulated chromatin loops drive efficient transcription in *Leishmania*": Data S2

**Chromosome 01**

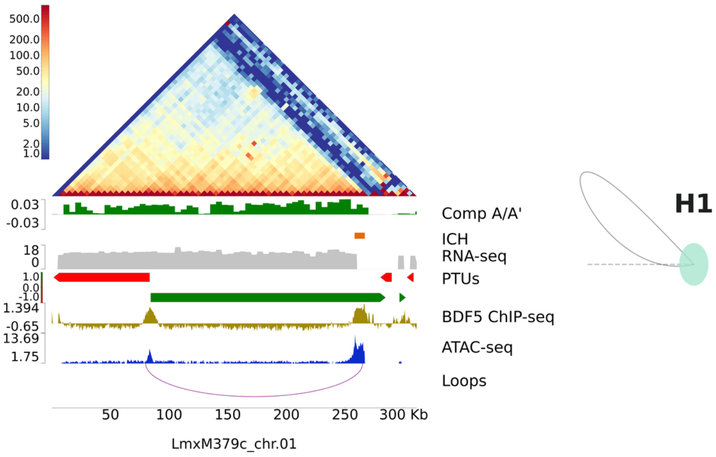


**Chromosome 02**

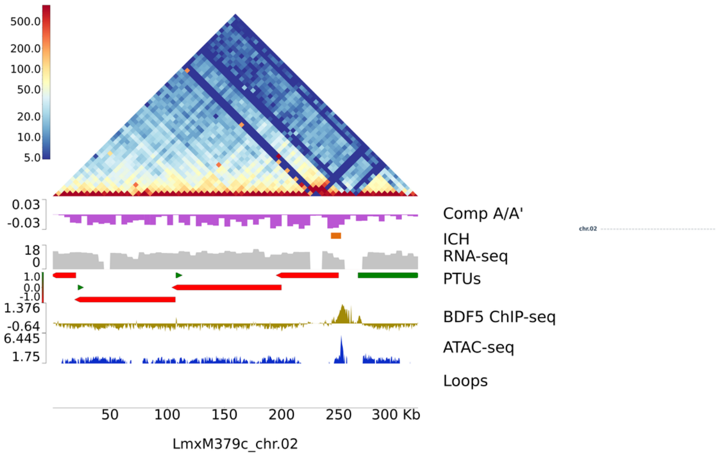


**Chromosome 03**

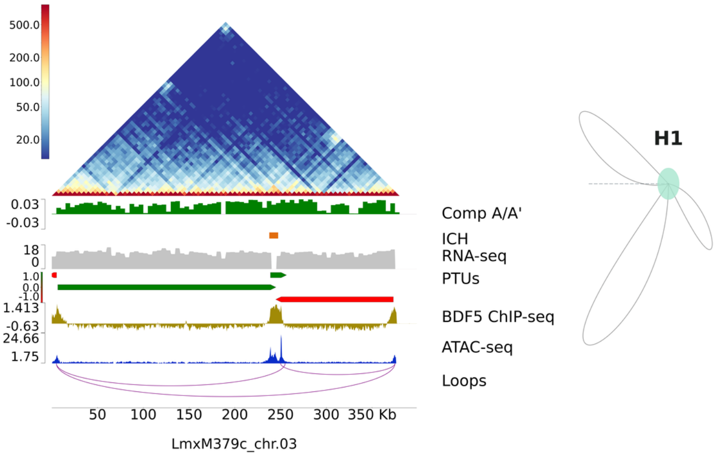


**Chromosome 04**

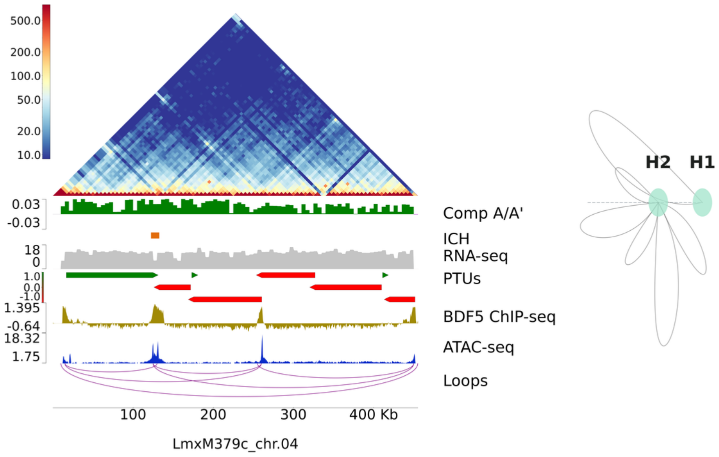


**Chromosome 05**

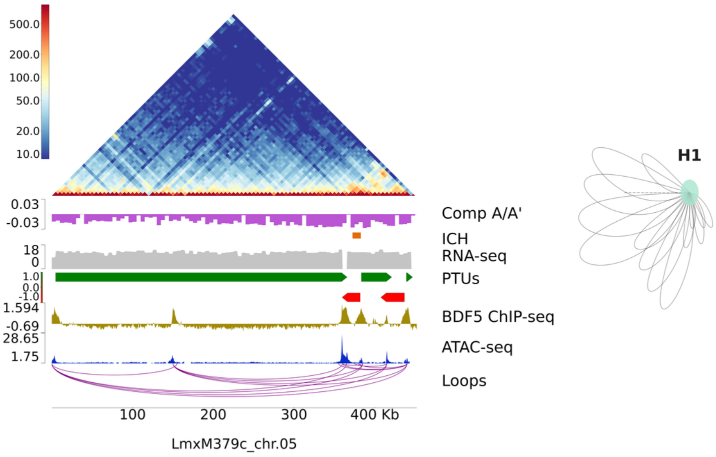


**Chromosome 06**

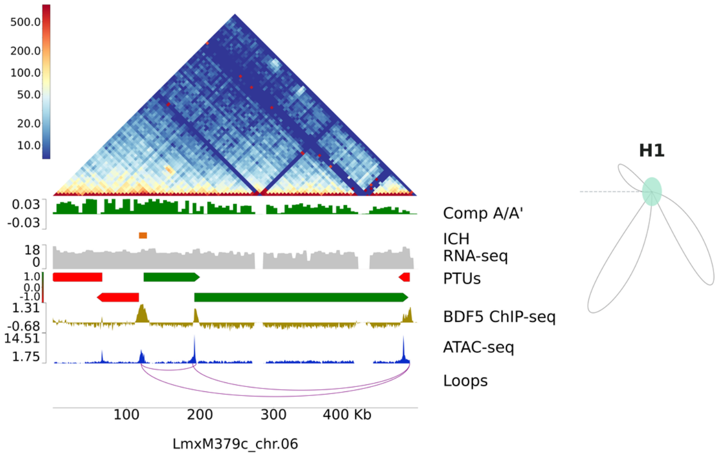


**Chromosome 07**

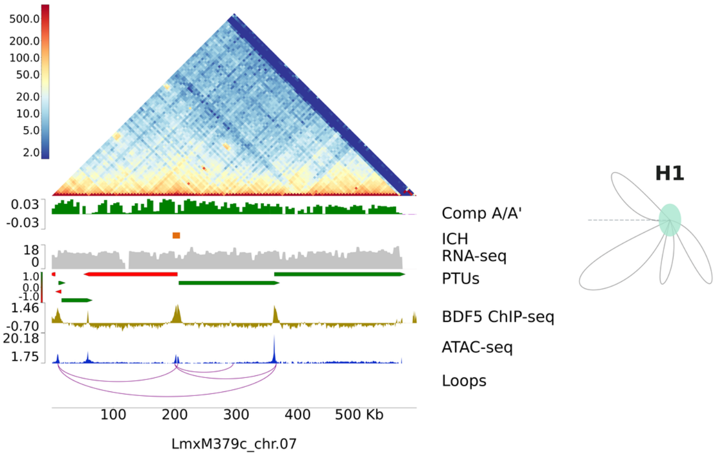


**Chromosome 08**

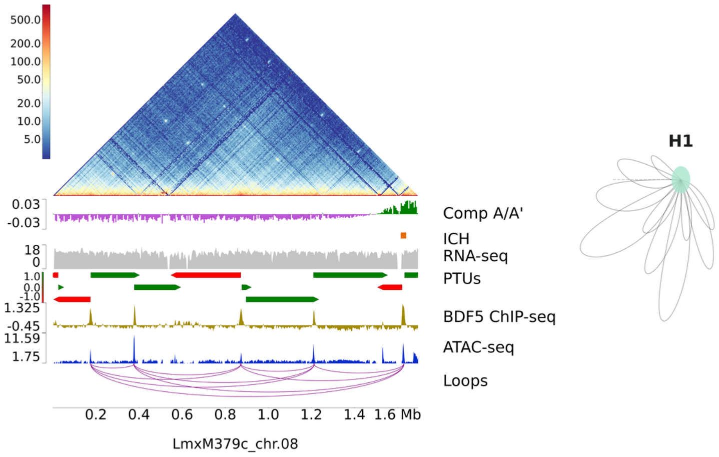

### Chromosome 09

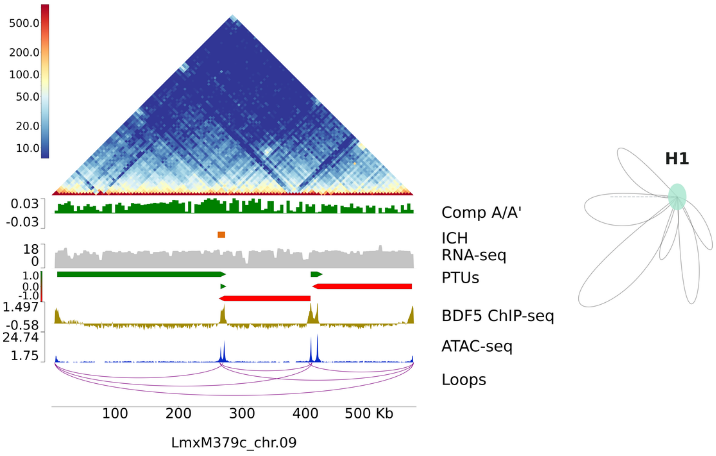


### Chromosome 10

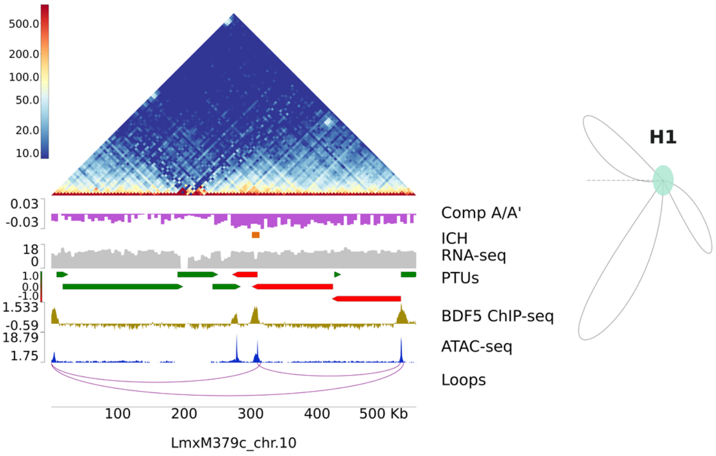


### Chromosome 11

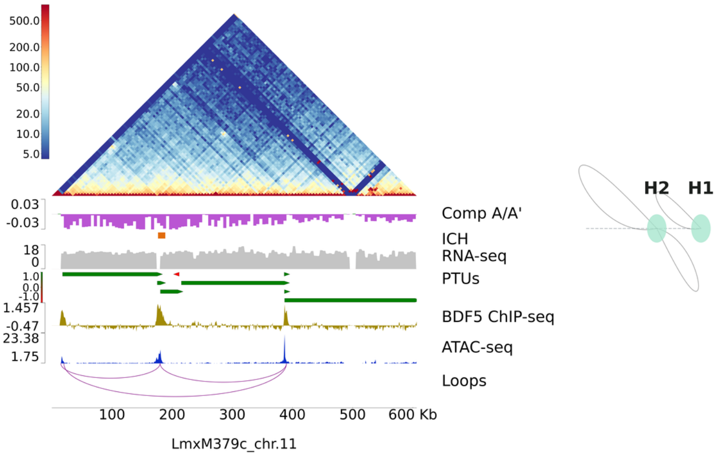


### Chromosome 12

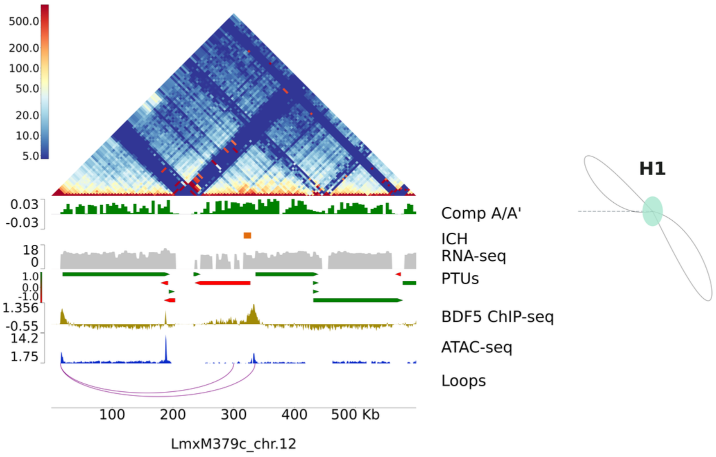


### Chromosome 13

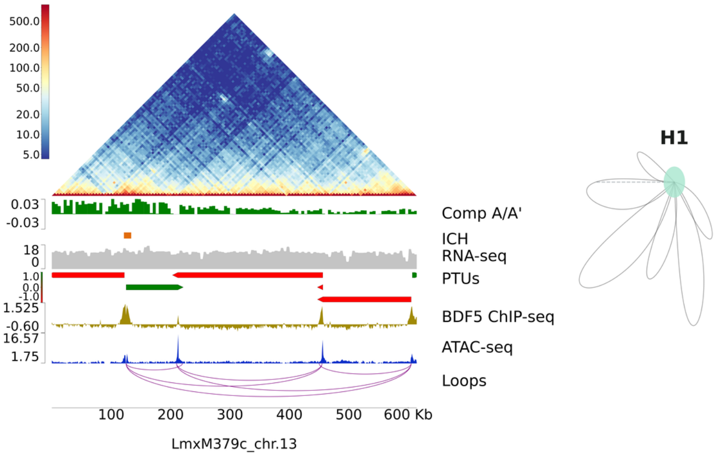


### Chromosome 14

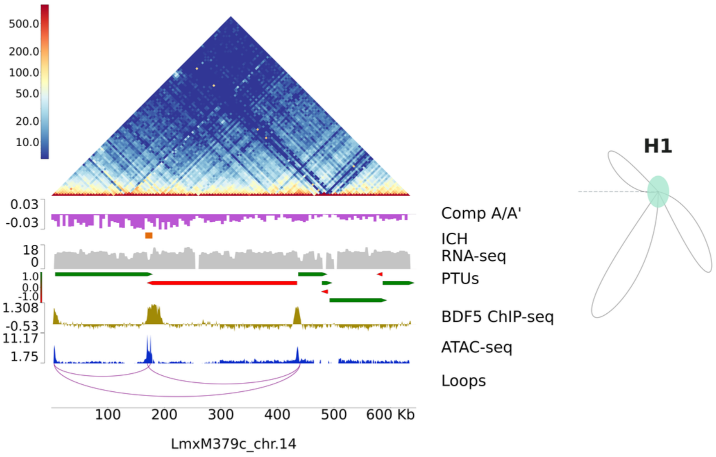


### Chromosome 15

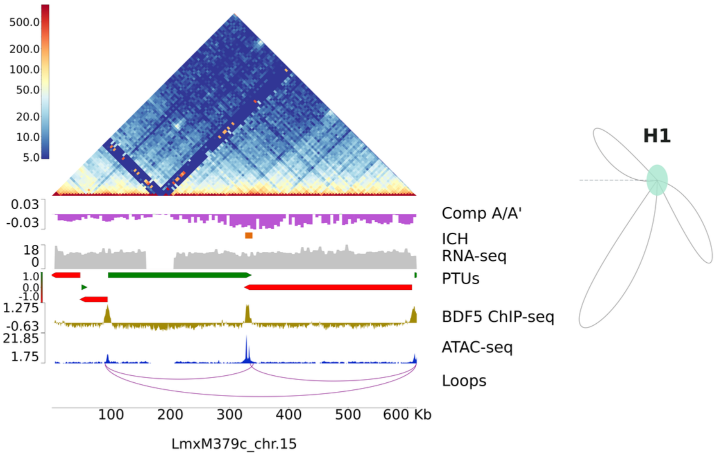


### Chromosome 16

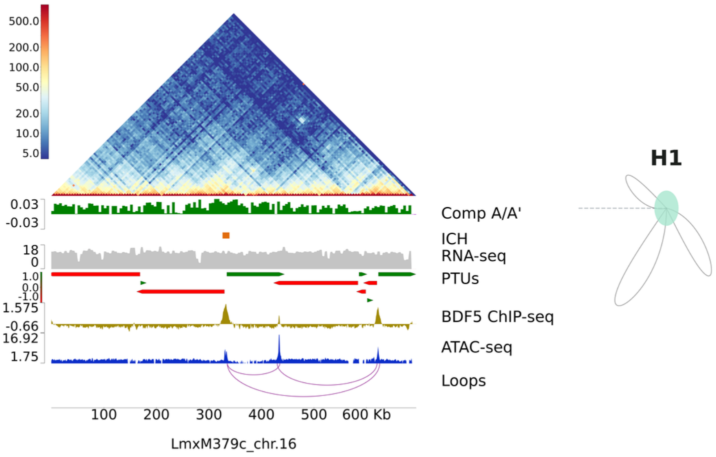

**Chromosome 17**

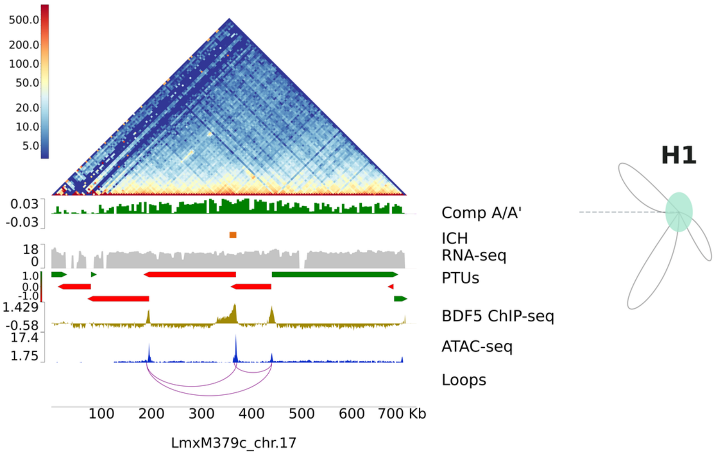


**Chromosome 18**

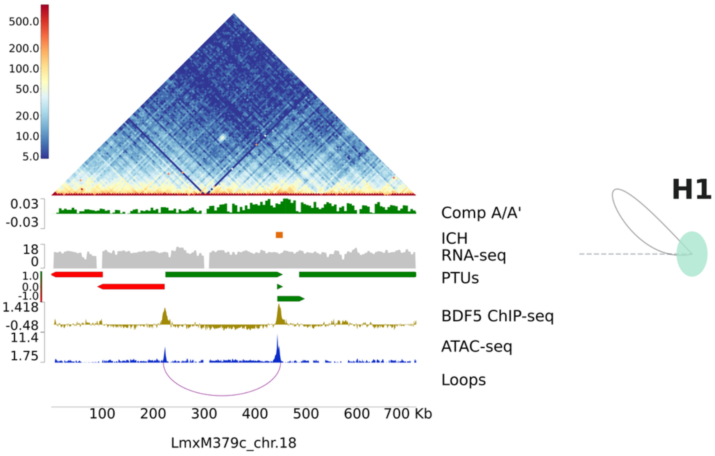


**Chromosome 19**

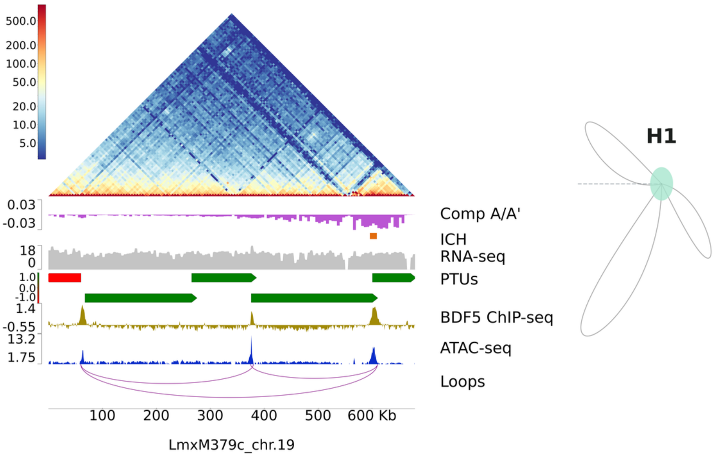


**Chromosome 20**

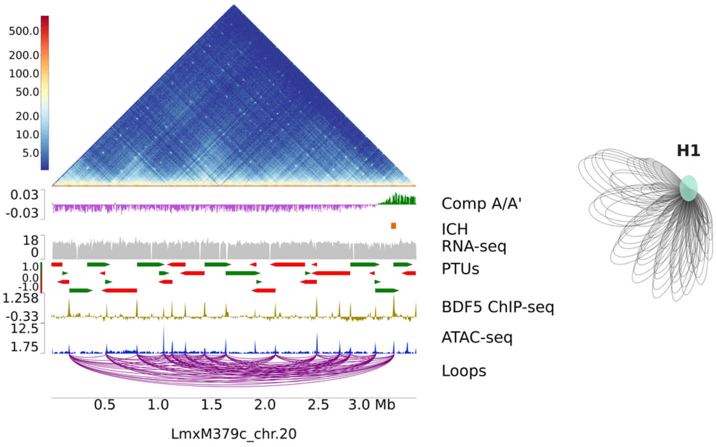


**Chromosome 21**

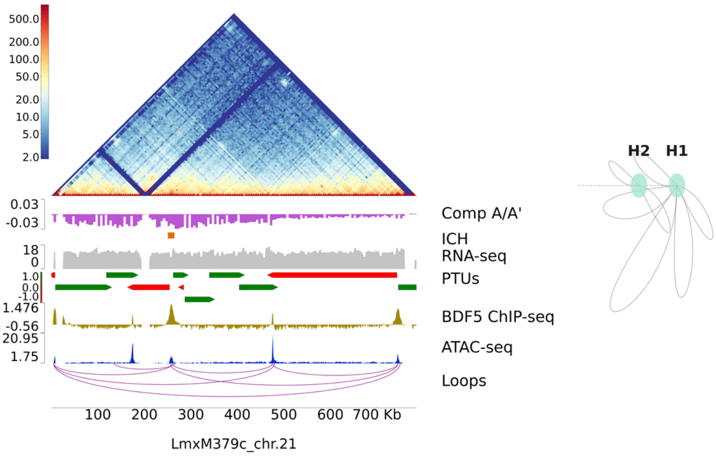


**Chromosome 22**

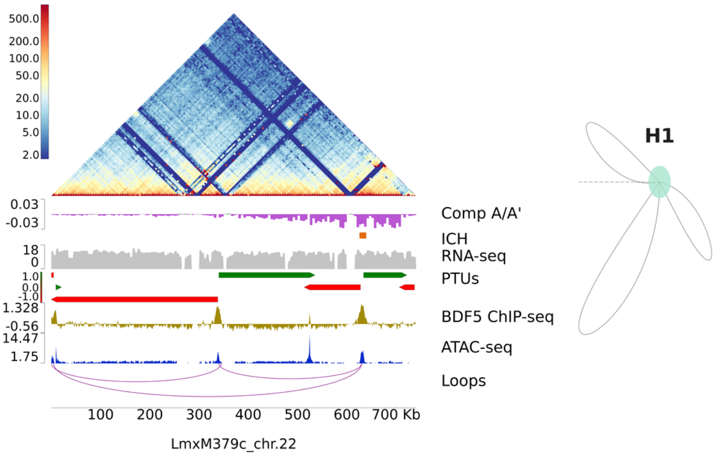


**Chromosome 23**

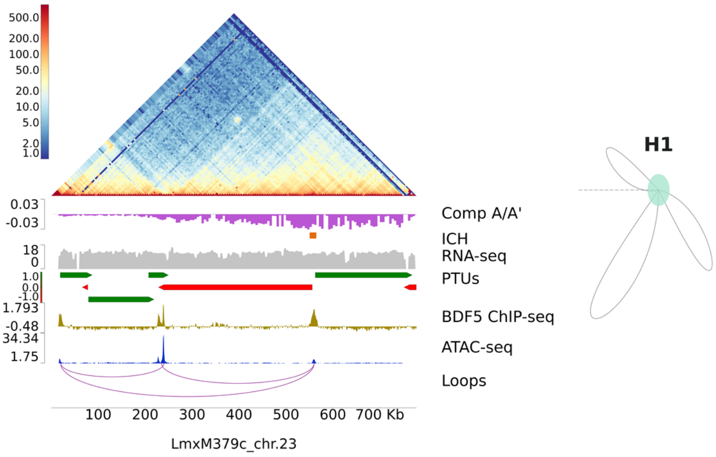


**Chromosome 24**

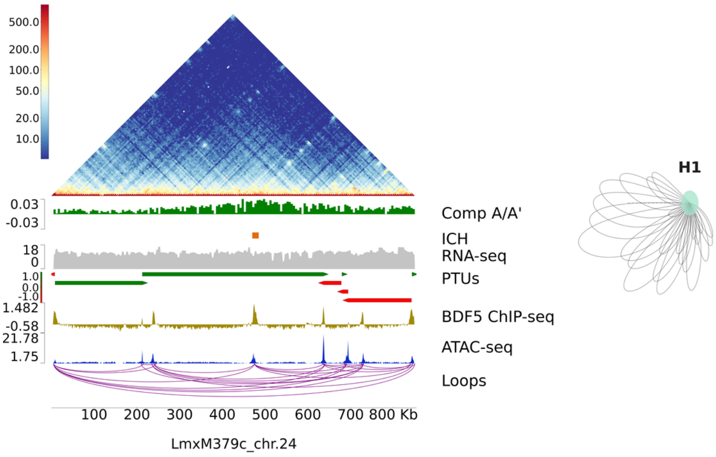

### Chromosome 25

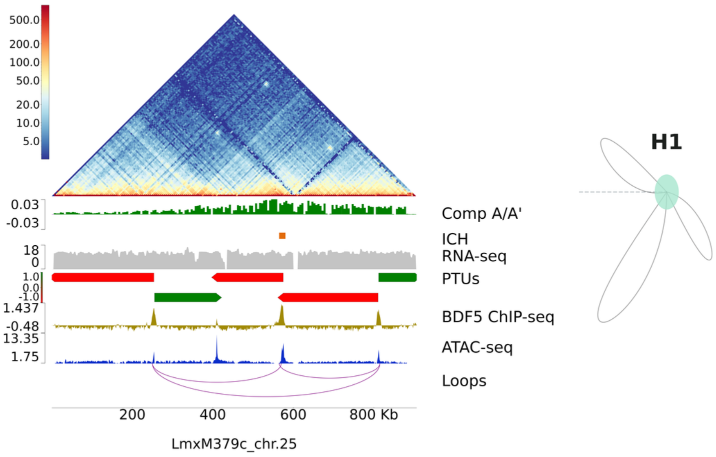


### Chromosome 26

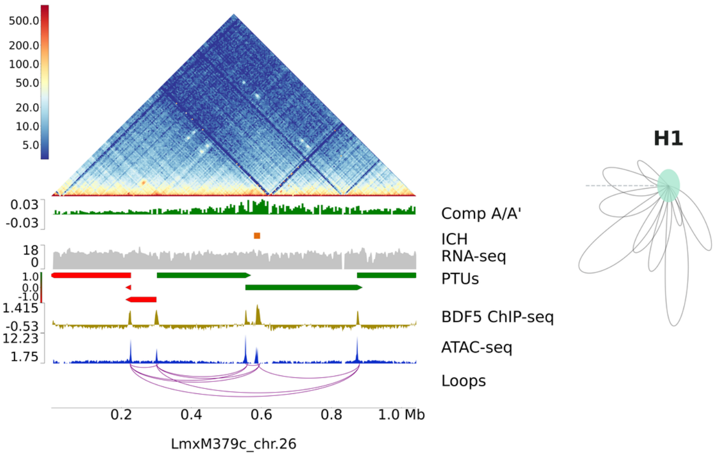


### Chromosome 27

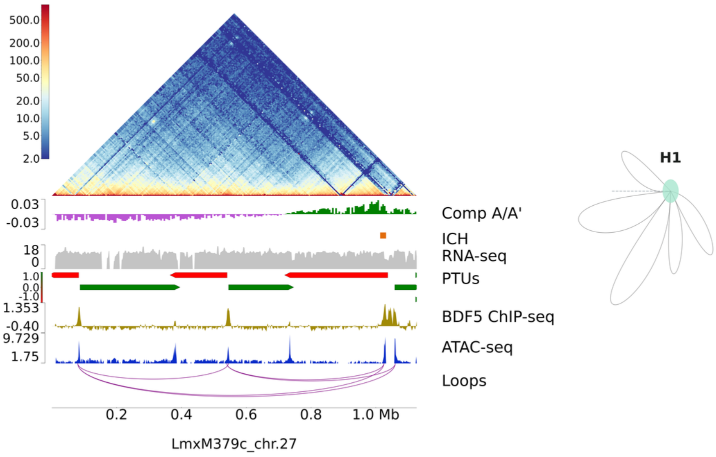


### Chromosome 28

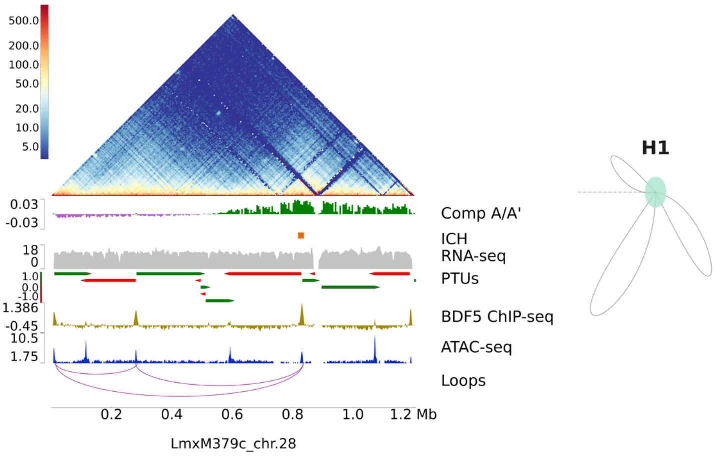


### Chromosome 29

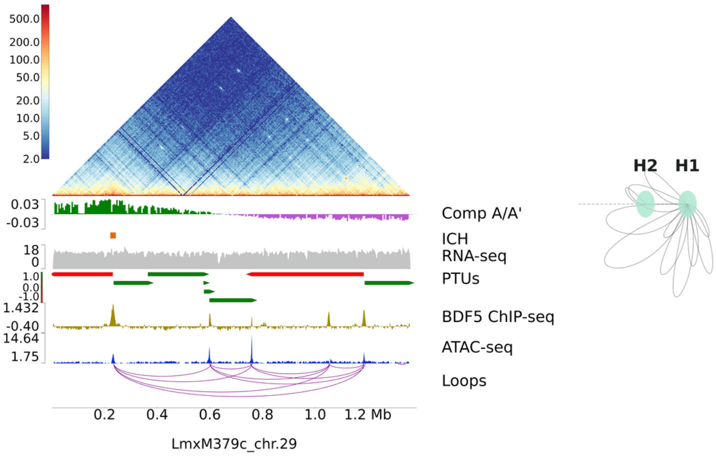


### Chromosome 30

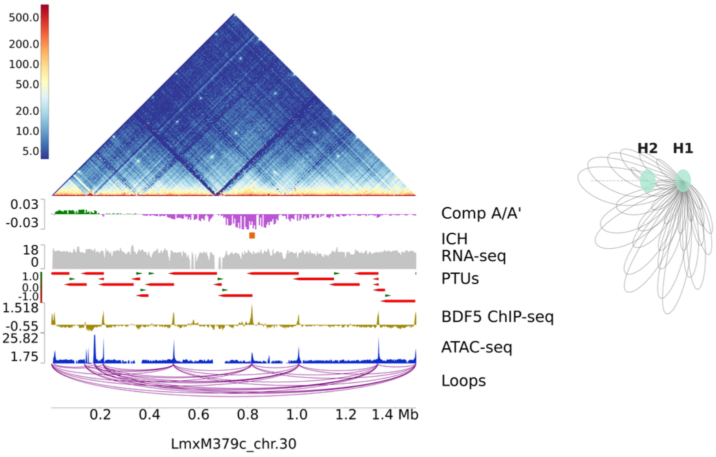


### Chromosome 31

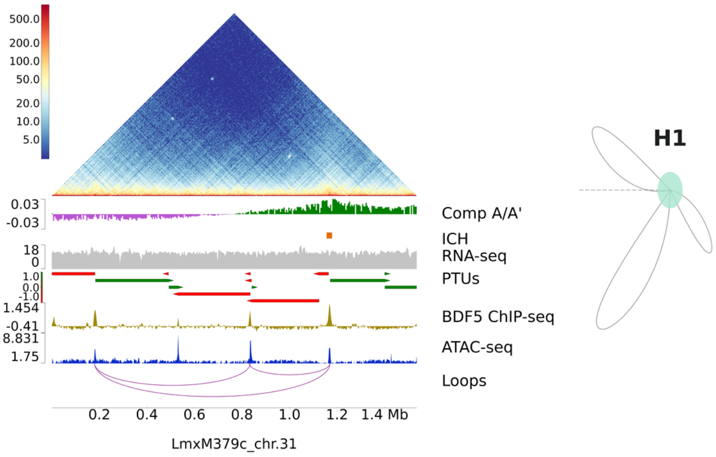


### Chromosome 32

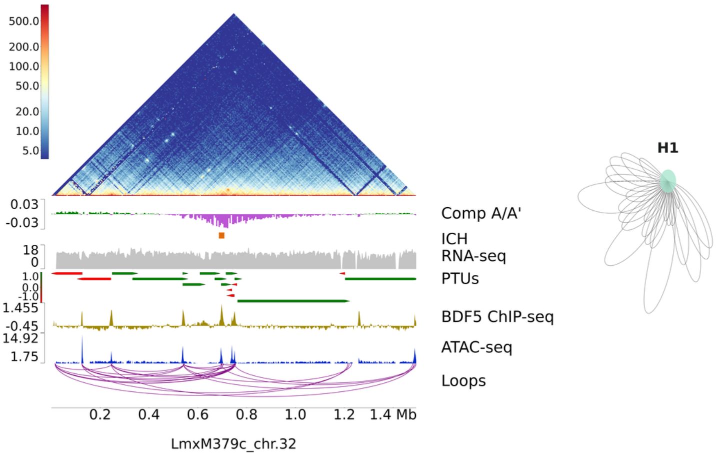

### Chromosome 33

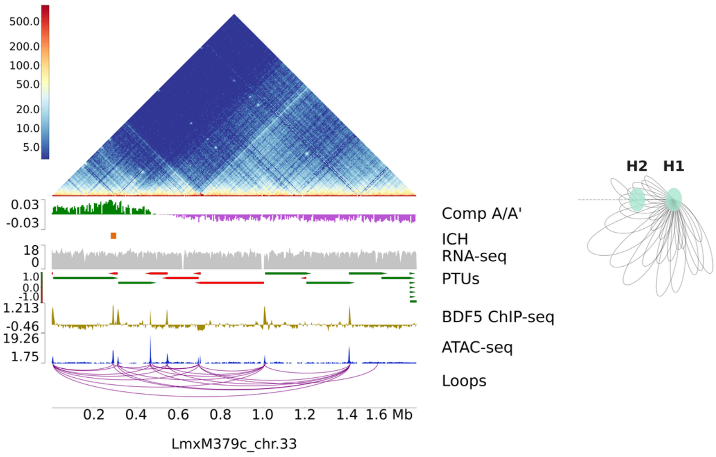


### Chromosome 34

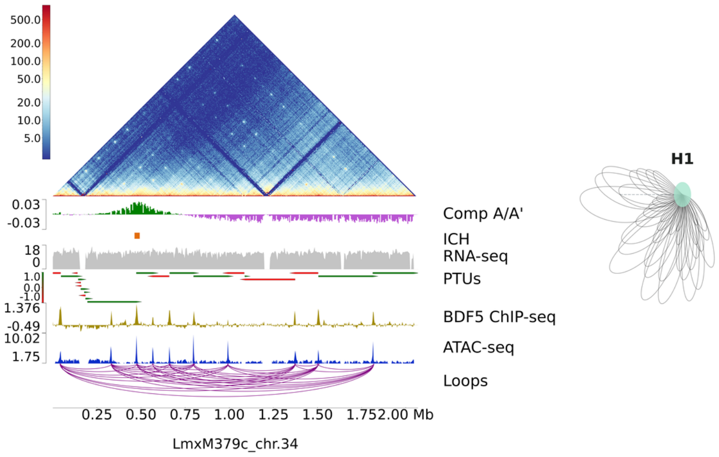
