## Supplementary Information for "DAC4-regulated chromatin loops drive efficient transcription in *Leishmania*"

*Corresponding author. Email: igor.cestari@mcgill.ca


**This file includes:**

Figures S1 to S11

Tables S1 to S4

Data S1 to S3 legends

Movie S1 legend

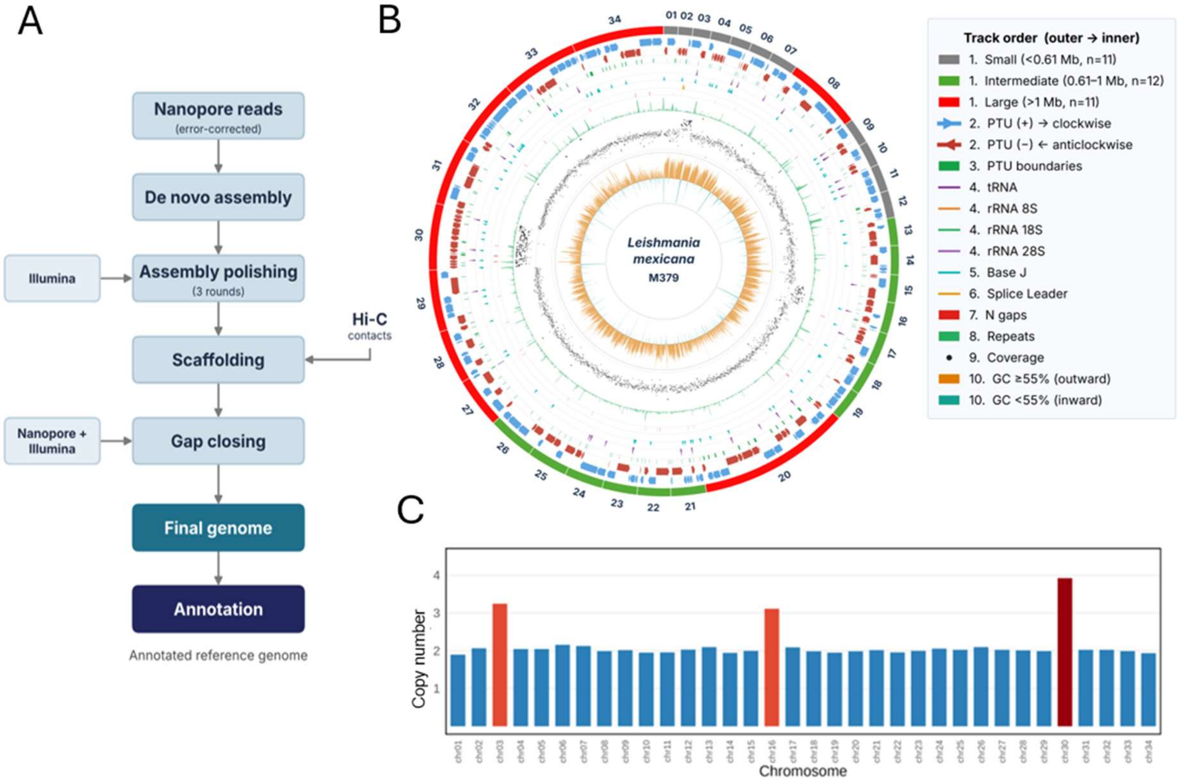


**Fig. S1. Genome assembly of *L. mexicana* MNYC/BZ/62/M379 strain expressing Cas9 and T7 polymerase. A)** Diagram of the steps used for genome assembly. **B)** Circos plot of the genome. All 34 assembled chromosomes are indicated. **C)** Chromosome copy number calculated based on sequence depth.

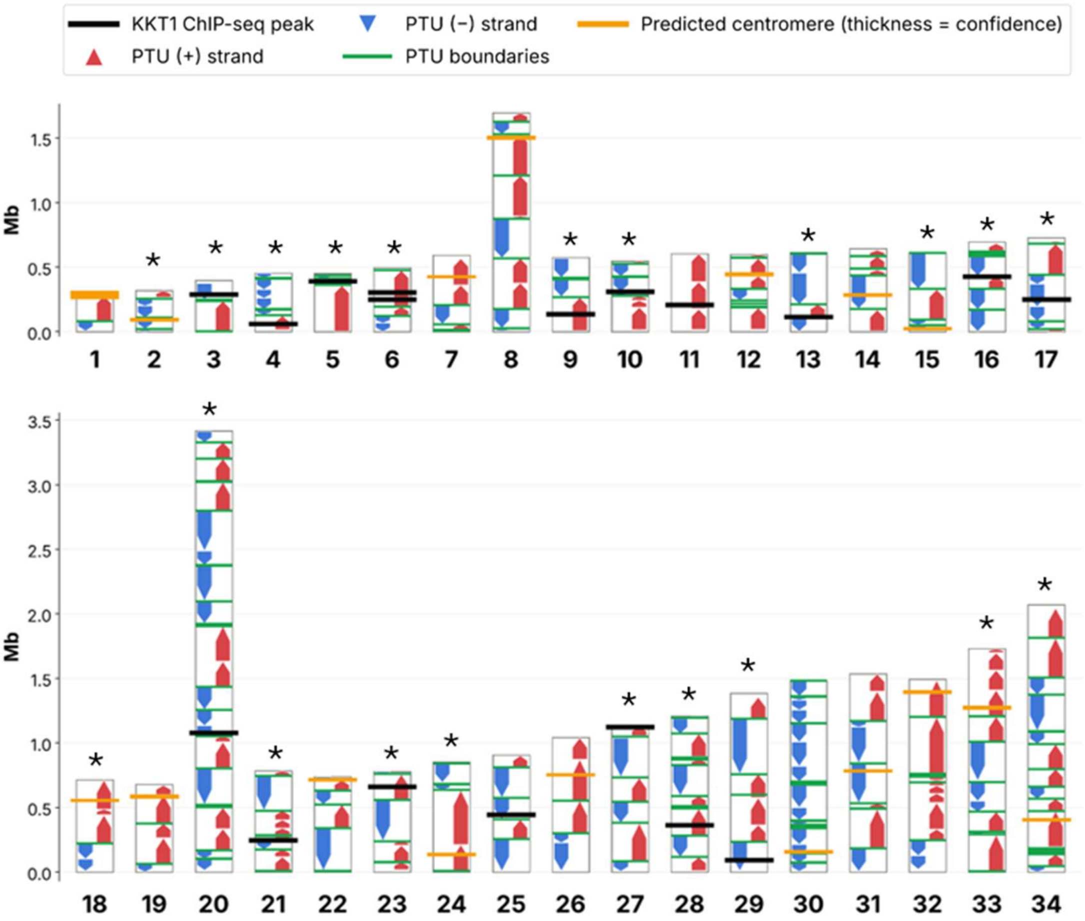


**Fig. S2. Mapping of centromeres in *L. mexicana* MNYC/BZ/62/M379 strain expressing Cas9 and T7 polymerase.** Centromeres were identified using KKT1 ChIP-seq data. For chromosomes without clear KKT1 ChIP-seq signal, centromeres were predicted (indicated by asterisks) based on the location of centromere repeat sequences. Asterisks indicate KKT1 ChIP-seq peaks or predicted centromere sequences that agrees with H3K36me3 ChIP-seq peaks (also present at centromeres) within 1 kb distance.

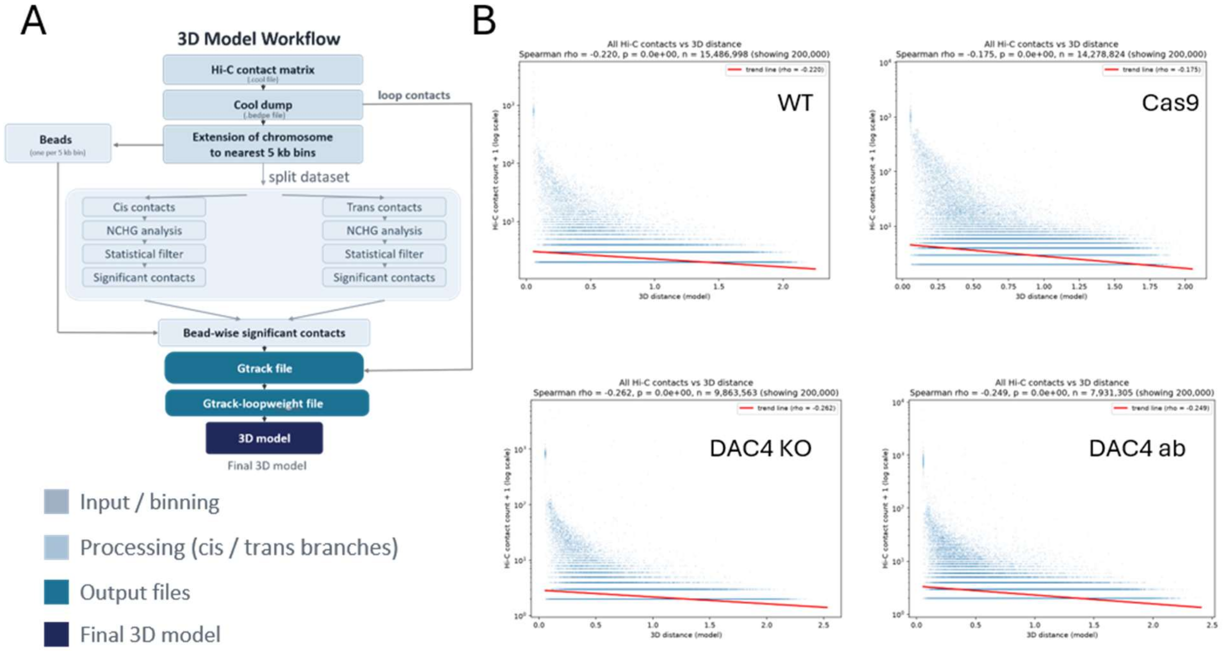


**Fig. S3. Three-dimensional (3D) model of the *L. mexicana* genome. A)** Diagram of the steps to generate a Hi-C-based 3D model of the genome. **B)** Distribution plot and Spearman correlation of Hi-C chromatin contacts counts versus (vs) chromatin distances from 3D model for the wildtype *L. mexicana.* The Hi-C based model was based on the haploid genome assembly using three summed and balanced Hi-C biological replicates at 5 kb resolution.

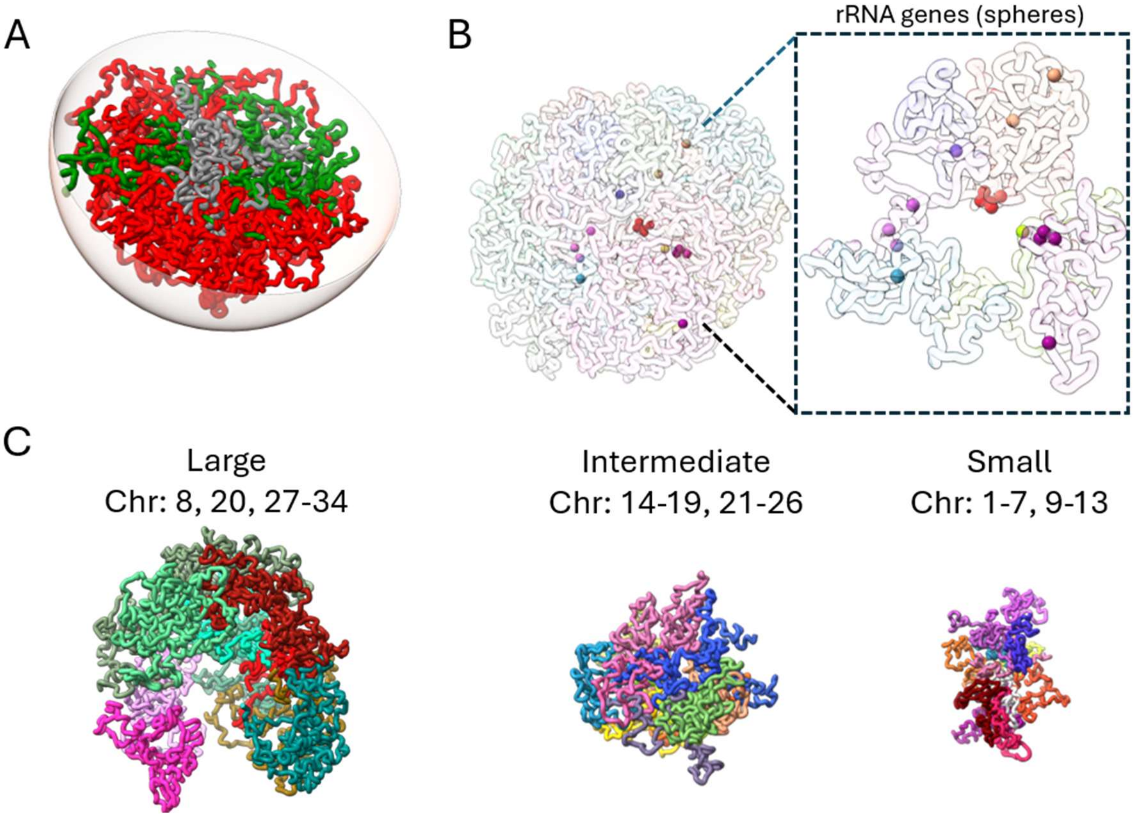


**Fig. S4. Three-dimensional (3D) model of the *L. mexicana* genome. A)** *L. mexicana* 3D genome model. The half-sphere with a 2 µm diameter indicates the nucleus size estimated from DAPI staining and microscopic analysis. Chromatin is modelled as beads, each representing a 5 kb DNA sequence. A section cut of the 3D-modeled chromatin is shown, with large (red), intermediate (green), and small (grey) chromosomes shown. Full model is shown if Fig. 1D and Movie S1. **B)** Locations of rRNA genes (spheres) in the 3D model are indicated in the inset. **C)** Model of large, intermediate, and small chromosomes. The Hi-C based model was based on the haploid genome assembly using three summed and balanced Hi-C biological replicates at 5 kb resolution.

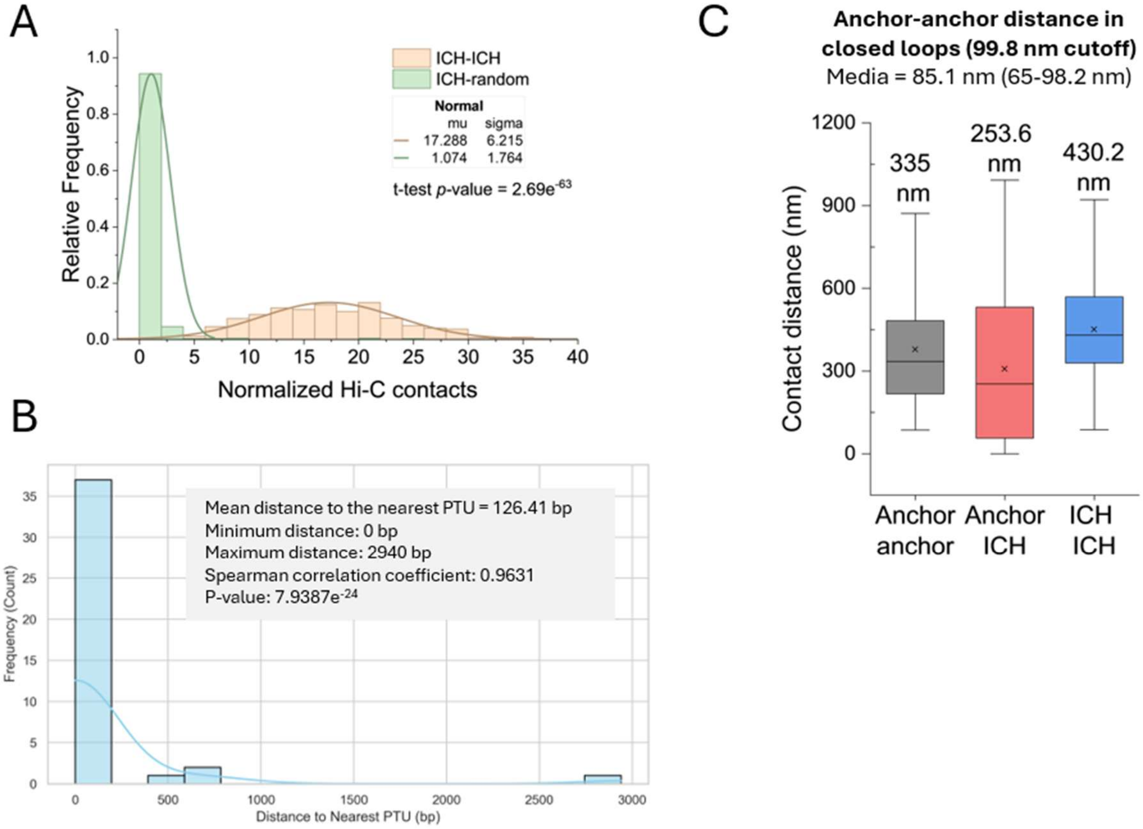


**Fig. S5. ICH loci contact enrichment and distance from PTUs. A)** Enrichment of ICH to ICH loci contacts compared with ICH to random loci contacts and statistical analysis. **B)** Distance of ICH to nearest PTU. The data show the distribution of all ICH locus across chromosomes. Only the nearest PTUs are considered in the analysis; if more than one PTU overlaps in distance to an ICH, they are included. **C)** Calculated ICH-to-ICH loci, ICH-loci-to-loop anchor, and loop anchor-to-loop anchor distances from 3D models. The models were generated using a 2 µm nucleus diameter. The median is indicated above each box. Closed loops are defined as those with distances lower than 99.8 nm (i.e., 3.5× the bead radius distance; each bead includes a 5 kb bin). The Hi-C based model was based on the haploid genome assembly using three summed and balanced Hi-C biological replicates. All contacts collected at 5 kb resolution.

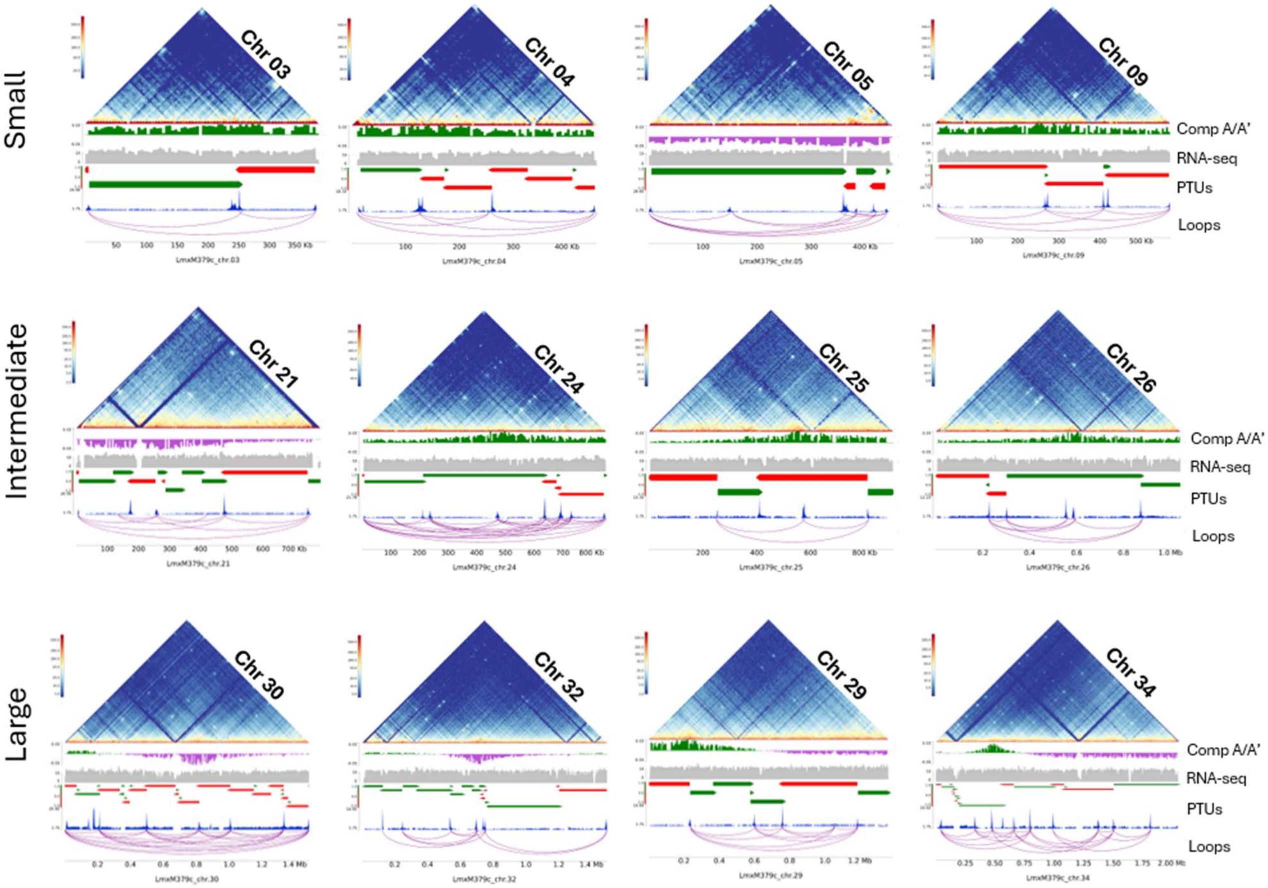


**Fig. S6. Hi-C heatmap of *L. mexicana* chromosomes.** Hi-C heatmap (5 kb resolution) of a subset of small, intermediate, and large chromosomes. Chromosome compartment (Comp A/A’), RNA-seq of wildtype *L. mexicana* promastigotes, ATAC-seq of promastigotes and loops are shown below each plot. Hi-C data from three biological replicates were summed and balanced. Data S2 show plots for all chromosomes.

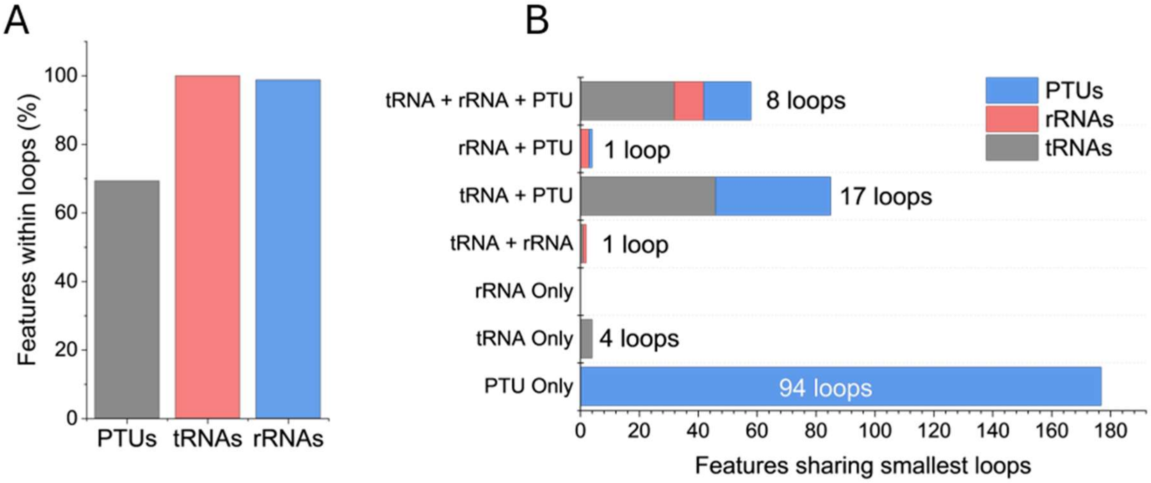


**Fig. S7. Quantification of non-overlapping loops by feature content. A)** Percent of features (PTUs containing mRNAs, tRNAs, rRNAs) within the smallest and non-overlapping loops. **B)** Number of features within the smallest and non-overlapping loops; i.e., loops are not counted twice if they share coordinates. PTUs include mRNAs only. Note that small features (e.g., rRNAs and tRNAs) often collapse into PTU loops because computational tools cannot reliably detect short-range loops. Only features in chromosomes were evaluated. Hi-C data from three biological replicates were summed and balanced. All contacts collected at 5 kb resolution.

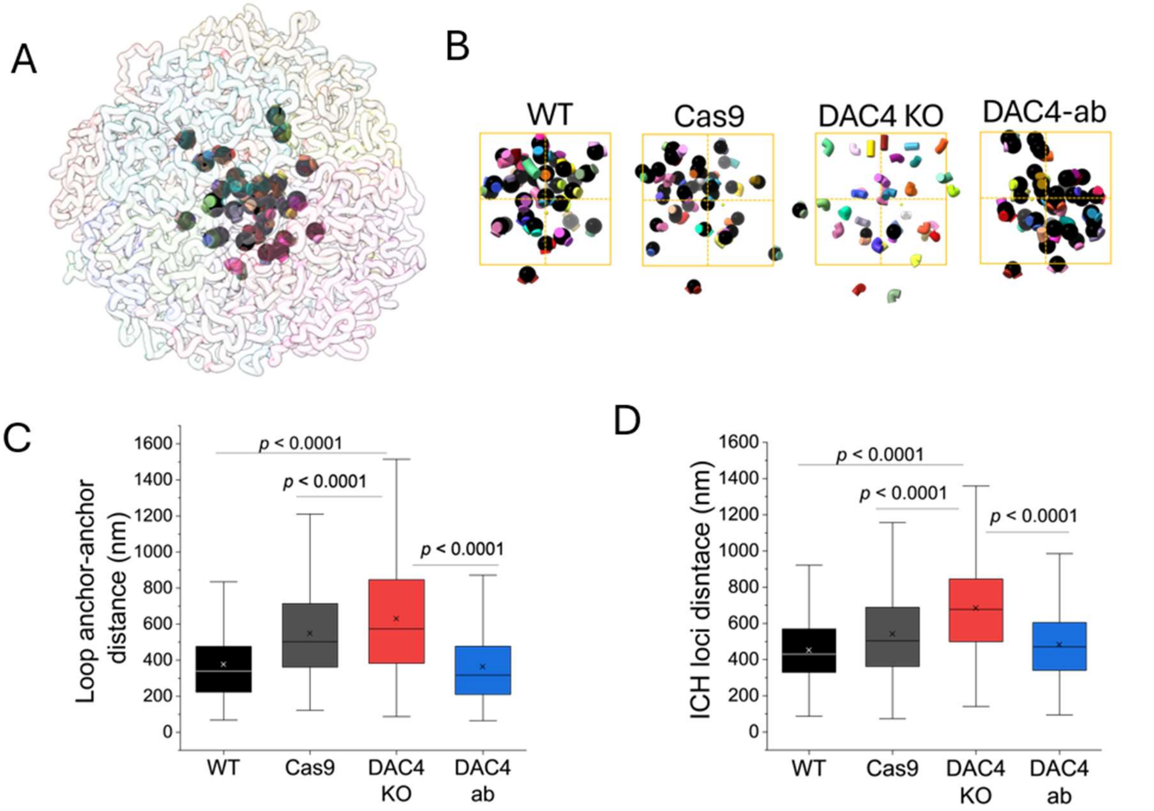


**Fig. S8. Loop anchor and ICH loci distances in *L. mexicana* Hi-C-based 3D model. A)** 3D model of WT cells shows all chromosomes (translucent colour), ICH loci (dark colour), and loop anchor locations (black spheres). **B)** Spatial location of ICH loci and loop anchors in WT, Cas9, DAC4 KO, and DAC4 ab cells. DAC4 KO loop anchors are dispersed (open); hence, they are not seen. **C-D)** Calculation of distances from loop-anchors (C) and between ICH loci (D). A 3,000,000 iterations were used for each 3D model. The Hi-C based model was based on the haploid genome assembly using three summed and balanced Hi-C biological replicates at 5 kb resolution.

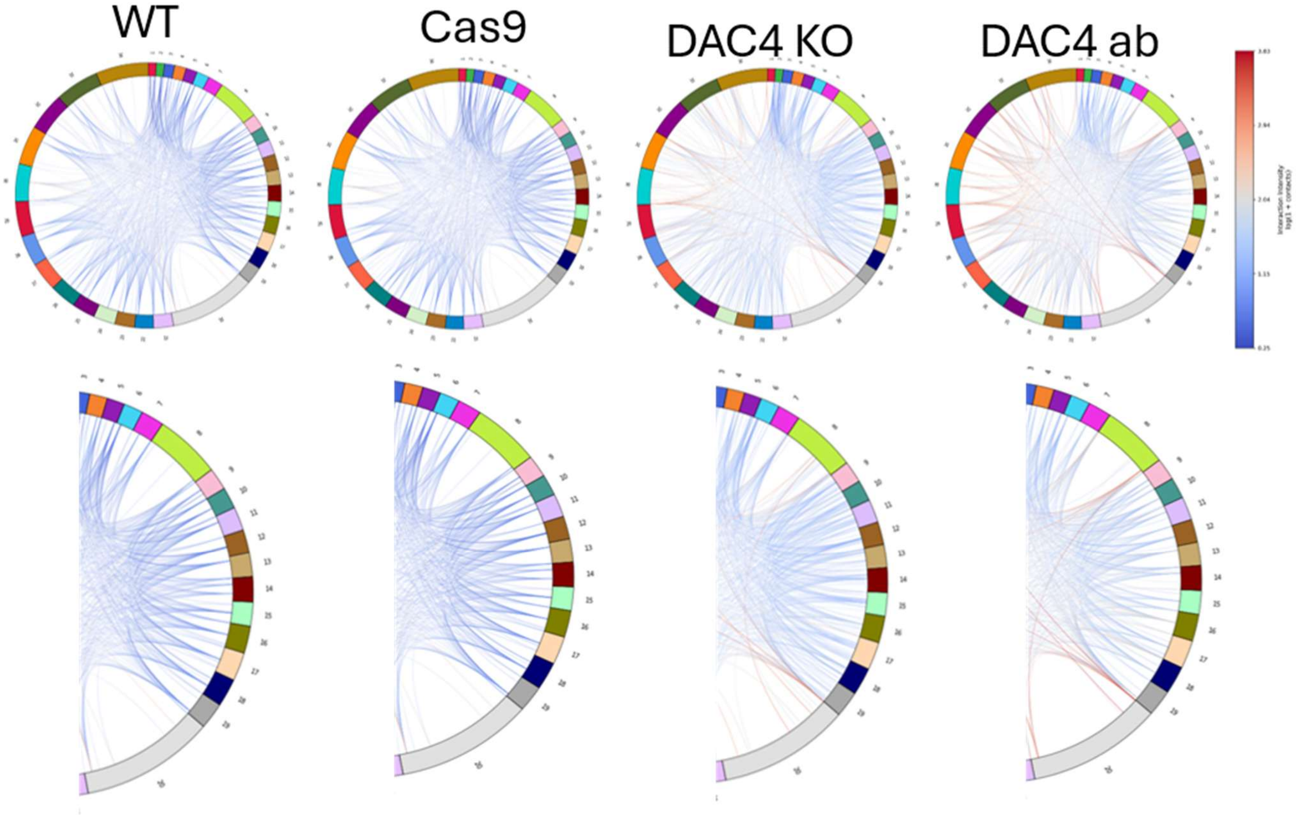


**Figure S9. Distribution of trans-contacts between *L. mexicana* chromosomes.** The Circos plots show the 5th percentile of enriched contacts in WT, Cas9, DAC4 KO, and DAC4 ab cells. Note the nonspecific contacts in DAC4 KO cells, contrasting with the enriched contacts at specific loci in WT, Cas9, and DAC4 ab. The top shows all chromosomes; the bottom shows a magnified subset of chromosomes. Data shown are from three biological replicates. Hi-C data for each cell type were summed, balanced, and normalized for comparisons. All contacts collected at 50 kb resolution.

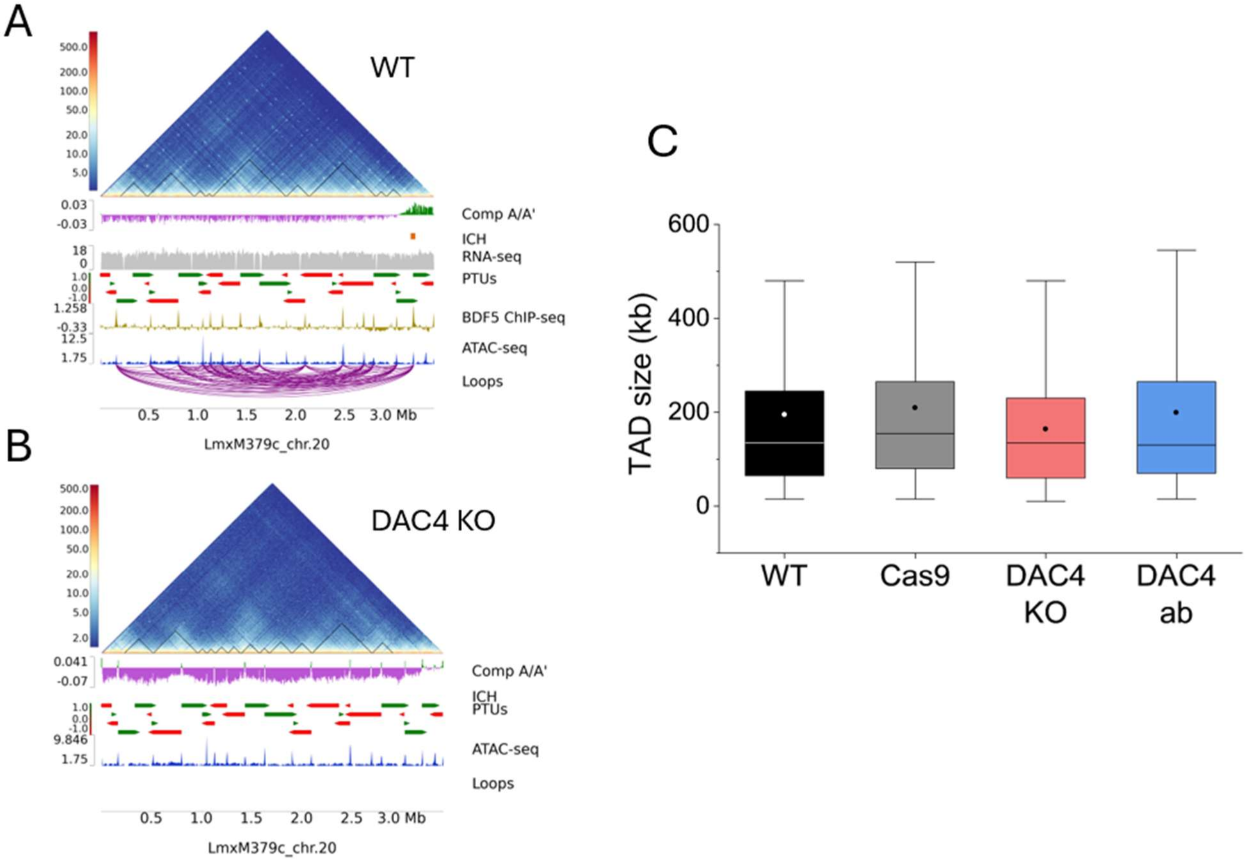


**Fig. S10. Detection of TADs in *L. mexocana.*** A-B) Hi-C heatmap of chromosome 20 in WT (A) and DAC4 KO (B) in *L. mexicana.* C) Quantification of TAD length in WT, Cas9, DAC4 KO, and DAC4 ab. TADs were identified using window-sliding steps of 5 kb, a threshold comparison of 0.05 (used for the Wilcoxon rank-sum test comparing contact frequencies on either side of the boundary against contacts crossing it), and a maximum depth (maximum distance upstream and downstream from a given bin) of 50 kb. For additional conditions, see Data S3.

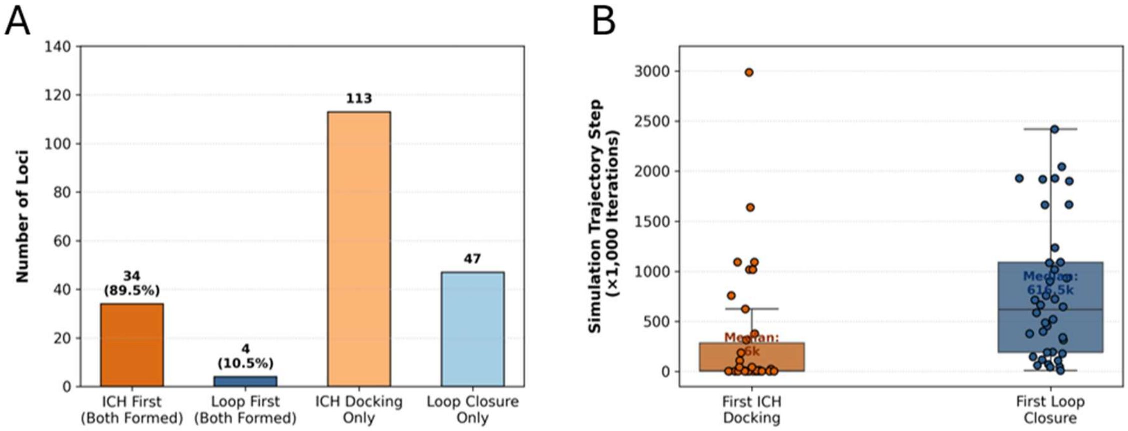


**Fig. S11. Stepwise formation of ICH and loops using Hi-C-based 3D genome simulation. A)** Breakdown of structural assembly order across evaluated genomic loci (n = 353 unique loop–ICH targets sampled every 3,000 Monte Carlo iterations across 1,000 sequential models; physical contact cutoff $\leq 3.5\times$ bead radius, 0.0998 simulation units, i.e. 99.8 nm). Among loci that formed both structures during the trajectory (n = 38), **89.5%** (34/38) docked at their ICH prior to loop closure (ICH First), whereas **10.5%** (4/38) folded into a closed loop first (Loop First). Among single-event loci, isolated ICH docking (ICH Docking Only, n = 113) outnumbered autonomous loop closure (Loop Closure Only, n = 47) by more than two-fold (n = 155 loci remained quiescent). **B)** Paired comparison of the first simulation iteration step at which dual-forming loci (n = 38) achieved ICH docking versus loop closure. The data show ICH form early during polymer simulations than loop closure. Boxes span the interquartile range (IQR), and whiskers extend to 1.5× IQR. Statistical significance was determined using a two-sided paired Wilcoxon signed-rank test ($p = 1.78 \times 10^{-4}$). The Hi-C based model was based on the haploid genome assembly using three summed and balanced Hi-C biological replicates at 5 kb resolution.

**Table S1.**
Features of the *de novo* assembled *L. mexicana* genome.

| ***Features*** | **Data** |
| ---: | :--- |
| *Chromosomes* | 34 complete |
| | 9 chromosomes with both telomeres |
| | 16 chromosomes with one telomere |
| *Mitochondrial genome (maxicircle)* | 1 |
| *Scaffolds* | 15 |
| *N50* | 1.12 Mb |
| *L50* | 10 |
| *Largest contig length* | 3.41 Mb |
| *Total genome length* | 32.5 Mb |
| *GC content* | 59.56 % |
| *Number of genes* | 8,663 |
| *Busco Completeness* | 100% |
| *Gaps* (Ns per 100 Kb) | 40.6 |

**Table S2. Centromere locations in *L. mexicana* chromosomes.** Centromeres were detected by analysis of ChIP-seq data from KKT1 (Garcia-Silva et al. 2017, EMBO Rep) or H3K36me3 (McDonald et al. 2022, Pathogens), or predicted based on centromere sequence repeats. The centromere center location was calculated as the midpoint of KKT1 ChIP-seq or predicted sequence. H3K36me3 within ± 15 kb of this midpoint was considered in the analysis. Asterisk (*) indicate H3K36me3 at 27Kb from predicted midpoint.

| ***Chromosome*** | ***Centromere location (center, bp)*** | ***Marker*** |
| --- | --- | --- |
| *LmxM379c_chr.01* | 285000 | predicted* |
| *LmxM379c_chr.02* | 95000 | predicted, H3K36me3 |
| *LmxM379c_chr.03* | 289311 | KKT1, H3K36me3 |
| *LmxM379c_chr.04* | 60921 | KKT1, H3K36me3 |
| *LmxM379c_chr.05* | 391672 | KKT1, H3K36me3 |
| *LmxM379c_chr.06* | 252191 | KKT1, H3K36me3 |
| *LmxM379c_chr.06* | 304375 | KKT1, H3K36me3 |
| *LmxM379c_chr.07* | 425000 | predicted, H3K36me3 |
| *LmxM379c_chr.08* | 1505000 | predicted, H3K36me3 |
| *LmxM379c_chr.09* | 137078 | KKT1, H3K36me3 |
| *LmxM379c_chr.10* | 311867 | KKT1, H3K36me3 |
| *LmxM379c_chr.11* | 208838 | KKT1, H3K36me3 |
| *LmxM379c_chr.12* | 445000 | predicted, H3K36me3 |
| *LmxM379c_chr.13* | 117132 | KKT1, H3K36me3 |
| *LmxM379c_chr.14* | 285000 | predicted, H3K36me3 |
| *LmxM379c_chr.15* | 25000 | predicted, H3K36me3 |
| *LmxM379c_chr.16* | 427542 | KKT1, H3K36me3 |
| *LmxM379c_chr.17* | 250264 | KKT1, H3K36me3 |
| *LmxM379c_chr.18* | 555000 | predicted, H3K36me3 |
| *LmxM379c_chr.19* | 585000 | predicted, H3K36me3 |
| *LmxM379c_chr.20* | 1078274 | KKT1, H3K36me3 |
| *LmxM379c_chr.21* | 247375 | KKT1, H3K36me3 |
| *LmxM379c_chr.22* | 715000 | predicted, H3K36me3 |
| *LmxM379c_chr.23* | 660271 | KKT1, H3K36me3 |
| *LmxM379c_chr.24* | 135000 | predicted, H3K36me3 |
| *LmxM379c_chr.25* | 443436 | KKT1, H3K36me3 |
| *LmxM379c_chr.26* | 755000 | predicted, H3K36me3 |
| *LmxM379c_chr.27* | 1123069 | KKT1, H3K36me3 |
| *LmxM379c_chr.28* | 365289 | KKT1, H3K36me3 |
| *LmxM379c_chr.29* | 93776 | KKT1, H3K36me3 |
| *LmxM379c_chr.30* | 155000 | predicted, H3K36me3 |
| *LmxM379c_chr.31* | 785000 | predicted, H3K36me3 |
| *LmxM379c_chr.32* | 1395000 | predicted, H3K36me3 |
| *LmxM379c_chr.33* | 1275000 | predicted, H3K36me3 |
| *LmxM379c_chr.34* | 405000 | predicted, H3K36me3 |

**Table S3. Statistics of Hi-C libraries.** Quantification of aligned reads, cis and trans contacts. Three biological replicates (cells grown in different days) of Wildtype, DAC4 KO, and DAC4 add-back libraries were processed in the same batch. Three biological replicates of Cas9/T7 libraries were prepared in a separate batch.

| ***Cell line*** | ***Replicate*** | ***Aligned reads*** | ***Cis contacts*** | ***Trans contacts*** |
| --- | --- | --- | --- | --- |
| *Wildtype* | 1 | 169,336,991 | 59,562,729 | 10,311,333 |
| | 2 | 186,914,897 | 76,714,842 | 14,694,254 |
| | 3 | 182,935,949 | 72,848,381 | 16,689,527 |
| | **Summed** | **539,187,837** | **209,125,952** | **41,695,114** |
| *Cas9/T7* | 1 | 129,742,979 | 27,356,196 | 12,154,115 |
| | 2 | 158,649,048 | 57,495,645 | 24,799,908 |
| | 3 | 129,742,979 | 27,356,196 | 12,154,115 |
| | **Summed** | **418,135,006** | **112,208,037** | **49,108,138** |
| *DAC4 KO* | 1 | 151,278,242 | 58,016,784 | 3,649,241 |
| | 2 | 210,047,010 | 73,976,005 | 7,177,554 |
| | 3 | 229,353,827 | 77,836,957 | 5,642,501 |
| | **Summed** | **590,679,079** | **209,829,746** | **16,469,296** |
| *DAC4 Add back* | 1 | 99,902,169 | 40,092,129 | 5,003,258 |
| | 2 | 93,374,787 | 37,301,530 | 4,767,211 |
| | 3 | 94,539,882 | 38,098,600 | 5,230,758 |
| | **Summed** | **287,816,838** | **115,492,259** | **15,001,227** |

**Table S4. Proteins differentially acetylated after DAC4 KO in *L. mexicana.*** Fold-change calculated for DAC4 KO compared to WT *L. mexicana*. Amino acid, aa. Position indicates the acetylated amino acid position in the protein sequence. Nuclear proteins with $p\text{-}value \leq 0.05$ are included**.** For a comprehensive list, see Maran et al. (24).

| ***Protein accession*** | ***Protein description*** | ***Position*** | ***aa*** | ***Acetylated peptide*** | ***Fold-change*** | ***p-value*** |
| --- | --- | --- | --- | --- | --- | --- |
| ***LmxM.20.1290*** | nucleosome assembly protein (NAP), putative | 175 | K | KGHGPQLDEDEDEEDDGAPGK(1)K | 3.61 | 0.000932931 |
| ***LmxM.26.1785*** | histone acetyltransferase subunit NuA4, putative | 257 | K | GK(1)GLGK(1)R | 2.38 | 0.048478304 |
| ***LmxM.26.1785*** | histone acetyltransferase subunit NuA4, putative | 261 | K | GK(1)GLGK(1)R | 2.38 | 0.048478304 |
| ***LmxM.10.0210*** | nucleolar protein 56, putative | 88 | K | K(0.907)VAK(0.093)SEANWELGVQDPK | 1.79 | 0.00027196 |
| ***LmxM.08_29.1720*** | histone H2A, putative | 125 | K | GGK(1)K(1)LK(1)ATPSA | 1.75 | 0.012113077 |
| ***LmxM.08_29.1720*** | histone H2A, putative | 127 | K | GGK(1)K(1)LK(1)ATPSA | 1.75 | 0.012113077 |
| ***LmxM.36.4590*** | PHD-like zinc-binding domain containing protein, putative | 503 | K | HK(1)YAMNCQFCQHVSGR | 1.74 | 0.000262073 |
| ***LmxM.28.0210*** | Histone H2B variant V | 5 | K | PPTK(1)GGK(1)RPIPLGGK(1)GK | 1.60 | 9.85637E-05 |
| ***LmxM.36.3780*** | Spindle pole body protein 1, putative | 10 | K | TYTYK(1)SGAVYEGTFDGNMR | 1.59 | 0.001297894 |
| ***LmxM.12.0130*** | Cell division protein kinase, putative | 270 | K | AGLGK(1)HALQQHR | 1.59 | 0.000730726 |
| ***LmxM.34.3940*** | Chromosome passenger complex (CPC) protein INCENP N terminal, putative | 15 | K | YPFTK(1)HGPR | 1.52 | 0.005972104 |
| ***LmxM.22.0060*** | transcription factor-like protein | 218 | K | EASFSCGSVCGK(1)SLR | 0.61 | 0.000190545 |
| ***LmxM.08_29.1720*** | histone H2A, putative | 127 | K | GGK(1)K(1)LK(1)ATPSA | 1.75 | 0.012113077 |

**Data S1. Identification of chromatin loops in *L. mexicana* promastigotes Hi-C.** The data show the coordinates of loops identified in wildtype, Cas9, DAC4 KO, and DAC4 ab cells. Search was performed using Hanna’s Hula Loop (HHL) algorithm. $p$-values and $q$-values (with Benjamini-Hochberg procedure, BH) are shown.

**Data S2. Hi-C maps and loop diagrams.** Left, Hi-C heatmap of all chromosomes at 5 kb resolution showing A and A’ compartments (Comp A/A’), location of ICH loci, RNA-seq of WT *L. mexicana* promastigotes, PTUs (arrows; green and red are + and – strands, respectively), BDF5 ChIP-seq, ATAC-seq, and loops. Right, Loop-and-hub diagrams based on loop coordinates.

**Data S3. Identified TADs in *L. mexicana* promastigotes Hi-C.** The data show the coordinates of TADs identified in wildtype, Cas9, DAC4 KO, and DAC4 ab cells. TADs were identified using hicFindTADs from HiCExplorer on all four samples with false discovery rate (Benjamini-Hochberg procedure) thresholds of 0.001, 0.01 and 0.05, maximum depths of 25, 50 and 100 kb, and steps of 5, 10, 25 and 50 kb, with the minimum depth kept at 15 kb.

**Movie S1. Hi-C-based 3D model of wildtype *L. mexicana* promastigotes genome.** The movie shows color colored chromosomes modeled at nucleus diameter of 2 µm. The outer sphere around the nucleus has 2.2 µm diameter. The movie shows outer chromosomes and inner chromosomes. After 30s of movie, chromosomes are color coded according to size, showing large chromosomes in red, intermediate chromosomes in green, and small chromosomes in grey. Model was developed with Chrom3D using Hi-C data from three biological replicates at 5 kb resolution. Replicates were summed and balanced. Beads correspond to 5 kb. A total 3.000.000 Monte Carlo iterations were used. Model based on haploid genome assembly.
